# Evaluation of Seed-Podded Common Beans and Associated Traits for Drought and Low Soil Phosphorus Tolerance under Tropical Conditions

**DOI:** 10.64898/2026.12.15.774419

**Authors:** Maxwell Lamptey, David Appiah-Kubi, James Yaw Asibuo, Stephen Yeboah, Richard Adu Amoah, Joseph Adomako, Emmanuel Asamoah Adjei, Agbesi Kwadzo Keteku, Patricia Amankwaa-Yeboah, Patricia Pinamang Acheampong, Zippora Appiah-Kubi, Alexander Wireku Kena, Benjamin Annor, Richard Akromah

## Abstract

Common bean is one of the highly consumed legume food crops, rich in protein and essential micronutrients. It is commonly cultivated in Central and South American, East, and South African countries. It is relatively new in West Africa and in Ghana in particular, due to climatic and other challenges. The selection of drought and low-phosphorus-tolerant common bean for the tropical regions, such as Ghana, is expedient for climate change events and food and nutrition security considerations. The objective was to identify drought and low-P-tolerant common beans and their associated traits under the Ghanaian tropical environment. Forty bean genotypes were used in factorial experiments, conducted in a randomized complete block design (RCBD) with water and phosphorus as factors under screenhouse conditions. The experiment was a 2 x 2 x 40 factorial with three replications in a RCBD. The screen house experiment was conducted at CSIR-Crops Research Institute, Kumasi, Ghana, in January 2019 during the minor season (dry season). Four ‘SEF-bean genotypes’, namely: ‘SEF15’, ‘SEF 47’, ‘SEF 60’, and ‘SEF 62’, were identified as superior for drought, low-P. These genotypes were characterized by traits of high mean values of yield components and root characteristics for drought adaptations, and were depicted in a PCA-biplot. A multilocation trial was conducted in the 2020 and 2021 major seasons at the deciduous forest and forest-savannah transition zones of Ghana, with 20 selected drought-tolerant genotypes (including the four superior genotypes and two local checks). It is hoped that the superior bean genotype(s) will be resilient against the adverse effects of climate change in a tropical environment and will produce a better product to be released as a cultivar.

## Introduction

Common bean is an important legume crop as food for human consumption because of its high protein, fiber, vitamins, and minerals, notably iron and zinc (Guild *et al*., 2017; Nwadike *et al*., 2018). It also tends to fix atmospheric nitrogen to improve soil fertility in marginalized soils in sub-Saharan Africa. Common bean cultivation in West African countries, particularly Ghana, is relatively new compared to the East and South African countries, where its cultivation is popular because of favourable environmental growing conditions (Darkwa *et al*., 2016). The selection of bean genotypes for the West African environment requires knowledge of adaptive traits against high temperature, drought stress and low available phosphorus, among others. Crop production is mostly rain-fed, and farmers in the sub-region are mostly smallholders who find it difficult to acquire or access irrigation facilities and cannot afford phosphate fertilizer due to its relatively high cost (Adjei-Nsiah *et al*., 2018).

Leguminous crops, on the other hand, are known to have high phosphorus (P) demand for the growth and development of plant biomass (da Silva *et al*., 2014; Margaret *et al*., 2014a; Shanka *et al*., 2018). Soils in sub-Saharan Africa are characteristically low in available P; this is due to soil erosion, P-fixation by oxides in acidic soils, continuous P-nutrient extraction without replenishment, and other factors (Margaret et al., 2014)

In breeding for drought-tolerant beans in the tropics, one underlying factor to consider is the heat tolerance level of the genotype. The common bean plant is sensitive to temperature, especially during the reproductive phase. The major effects of high temperature are usually expressed as inhibition of pollen-fertility, flower drop, and pod abortion, which leads to substantial loss in grain yield (López-Hernández and Cortés, 2019; Soltani *et al*., 2019; Vargas *et al*., 2021).

Bean genotypes tolerant to drought, low-P, and heat stress have been developed by the International Center of Tropical Agriculture (CIAT) with its national partners in Africa (Beebe *et al*., 2008; Mukankusi *et al*., 2018); from interspecific crosses of common bean (*Phaseolu*s *vulgaris*), with other *Phaseolus* species (*P*. *acutifolius*, *P*. *coccineus,* and *P. dumosus*). The “BFS” bean genotypes are drought-tolerant and known to have enhanced adaptation to low soil fertility. The “SEF” and “SER” genotypes were developed to adapt to drought and heat tolerance. The SMC, SMR, and SMN lines are tolerant to drought with high mineral (Fe) content in seed (Suárez *et al*., 2020; Smith *et al*., 2022). The objective of this study was to select superior common bean genotypes that are tolerant to drought and low-P stress under a tropical environment.

## Materials and Methods

### Study site

The experiment was conducted in a screen house at CSIR-Crops Research Institute, Fumesua-Kumasi (N 6 ° 42.832’ W 1°31.845’) in January 2019, which was in the dry season, characterized by low humidity and dry air with no rain.

### Genetic materials

Forty (40) common bean genotypes (Table 1) were selected based on yield evaluation conducted earlier under field conditions and were used for the screen house experiment.

**Table 1.** List of selected 40 best performing common beans used in the screen house experiment.

|  |  |  |  |
|---|---|---|---|
| 1.SMR_113 | 11. SEF_29 | 21. SMC_160 | 31. SEF_62 |
| 2. SMC_158 | 12. BFS_35 | 22. SEF_64 | 32. SMC_161 |
| 3.SEF_17 | 13. BFS_60 | 23. BFS_59 | 33. SMC_146 |
| 4. SMN_63 | 14. SMR_107 | 24. SEF_28 | 34. SEF_47 |
| 5. SMN_58 | 15. BFS_39 | 25. SEF_55 | 35. BFS_67 |
| 6. BFS_30 | 16. SMC_155 | 26. SEF_10 | 36. ENNEPA (check variety) |
| 7. SMC_159 | 17. SMR_103 | 27. SEF_52 | 37. SEF_15 |
| 8. SMR_118 | 18. SMR_101 | 28. BFS_62 | 38. SMR_129 |
| 9. SMC_157 | 19. AWASH_1 | 29. SMR_128 | 39. BFS_55 |
| 10. SMR_127 | 20. SEF_60 | 30. SEF_44 | 40. SEF_68 |

The genetic background information of the common bean genotypes used in this study is attached as a Supplementary (Supplementary Table S1).

### Screen house experiment

Forty bean genotypes were evaluated for the screen house experiment, which included a released variety (Ennepa) as a non-drought variety. The experiment was laid out as a 2 X 2 X 40 factorial in a randomized complete block design (RCBD) with three replicates. There were three factors, namely: genotype, phosphorus and water. The phosphorus and water were assessed at two levels each, i.e., low and optimum phosphorus (P); and water stress (water stress at terminal drought), and optimum water (water applied from germination to physiological maturity) treatment application. Overall, there were 160 treatment combinations, i.e., 2 levels of phosphorus application X 2 levels of water application X 40 bean genotypes. Each treatment combination was replicated three times, making a total of 480 experimental plant units (a bean plant in a pot).

### Phosphorus and water treatment application

Two levels of phosphorus fertilizer were applied: an optimal application of 100 kg P/ha of triple super phosphate (TSP) equivalent (P_2_), i.e., 0.112g of TSP/kg soil; and a low-P soil (P_1_), i.e., unamended soil. The total amount of optimum TSP used per pot was 0.364 g. i.e., 0.364g of TSP/3.25 kg of potted soil (Supplementary 2). Two levels of water regimes were studied: optimum water (W_2_) (equal volumes of 250 ml of water measured) from germination to maturity, water stress (W_1_) up to the vegetative stage, followed by terminal drought (withdrawal of water) during flowering to physiological maturity. The following levels of treatment formed the basis of the factorial experimental treatment (T_1_, T_2_, T_3_ and T_4_) as illustrated below:

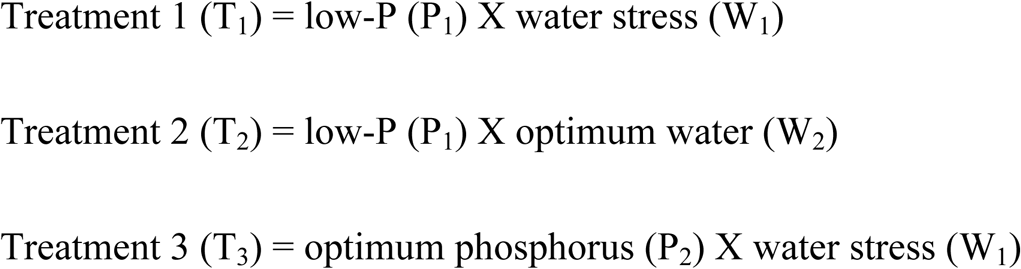

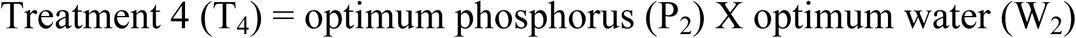

### Soil sample collection and mineral analysis

A demarcated land area (20 X 20 m) (a known area of intensive cultivation to be low in soil phosphorus) was cleared from weeds, and a soil sample was collected from the depth of 0.0 – 20.0 cm, and was steam-sterilized at 121 ℃ for 30 minutes before conducting physical and mineral analysis. An amount of 3.25 kg of sterilized soil sample (loamy sand) was placed in each PVC column (pot). The pot used in this study consisted of a PVC pipe cut to a length of 24.2 cm with a fixed diameter of 11.3 cm. It was vertically seated in a perforated cover at the bottom to allow excess water to drain off.

Soil analysis was conducted at the soil science laboratory of the Crop and Soil Sciences Department of KNUST, and the results of laboratory analysis of mineral and physical properties of soil samples used are shown in Tables 2 and 3. Minerals of the soil sample was conducted to assess the level of available phosphorus using by the Bray-1 method, providing a baseline amount of TSP to be applied for phosphorus treatment. The available P in the soil sample was low (5.4 mg/kg soil), justifying its use as a low-P (P-stress) condition for the experiments. The organic carbon was estimated by the wet oxidation Walkley and Black method, and the total nitrogen was estimated by the macro-Kjeldahl method.

**Table 2.**
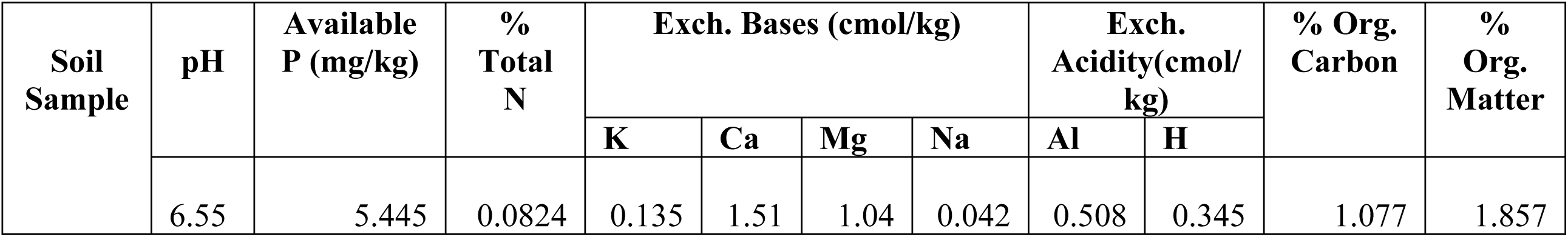
Mineral analysis of soil used in the Screen-house experiment.

**Table 3.** Physical properties of soil used at the Screen-house experiment.

| **Soil Sample** | **% Sand** | **%Clay** | **% Silt** | **Textural class** | **Water holding capacity** |
|---|---|---|---|---|---|
|  | 83.20 | 6.40 | 10.40 | Loamy sand | 14.0 |

## Data Collection

### Measurement of Ambient Temperature at Screen-house

Temperature-humidity data sensor logger (Supco ®. SL500TH. SN: 05151131CF) was activated to record and save temperatures and relative humidity values at three–hour intervals from the period of plant emergence, through flowering to physiological maturity of bean genotypes under evaluation in the screen house conditions.

### Measurement of Vegetative Index using CM1000 NDVI remote sensor meter

The CM1000 NDVI (Normalized Difference Vegetative Index) remote sensor meter reading was reported on a scale of −1.0 to 1.0 and measured during daylight. The NDVI value is a measure of the relative greenness of a leaf still attached to the plant. The individual leaf of the trifoliate of the common bean plant was measured, and average NDVI values were recorded.

### Measurement of Chlorophyll Content using CCM-200 plus Chlorophyll Meter

The chlorophyll meter (non-destructive hand-held meter) measures chlorophyll of intact plant leaf samples, and the value is measured as Chlorophyll Content Index (CCI). The parameter was measured based on optical absorbance in two different wavebands (653 nm and 931 nm). The individual leaf of a trifoliate of the common bean plant was measured, and the average CCI values were recorded for that particular plant. CCI readings were recorded for all 480 plants at the pre-flowering stage (just at flowering) in the three replicates.

### Measurement of soil moisture using Pro-Check 10HS Soil Moisture Sensor

The Pro-Check 10HS (Decagon Devices, Inc.) soil moisture sensor was used to measure soil water content as m^3^/m^3^ (volumetric water content m^3^ water /1 m^3^ total soil volume). Soil moisture content is defined as the volume of water (V*w*) that could be removed from a volume of soil (V*s*) by drying soil at 105 ℃. The meter probe (sensor) was dipped inside the soil sample, and readings were recorded. As a precautionary measure, subsequent measurements were taken from the same holes created by the preceding probe fork reading, meaning one hole per sensor with minimal soil disturbance.

### Imposing “terminal drought”

Technically, a terminal drought is imposed at the flowering stage, where water is withdrawn till pod-filling to physiological maturity with no further watering. In this study, terminal drought was imposed at the pod initiation stage because we were confronted with the disruption of flower growth and development due to high ambient temperature experienced in the screenhouse. This resulted in some bean genotypes not flowering, others flowered but had their flowers aborted, some podded but had their pods dropped, and the remaining genotypes endured the heat stress and developed pods with seeds at physiological maturity (i.e. seed-podded common beans).

To standardize the amount of water applied at field capacity, 750 mL of water was used to saturate the potted soil (3.25 kg of soil sample) in the evening, following the initiation of pod development. Excess water was drained until the following morning (12 hours) under gravity to achieve a field capacity. Soil moisture measurements were taken with a ProCheck-10HS moisture sensor (DECAGON DEVICES) the following morning (Day 1) and on subsequent mornings from Day 1 to Day 14. No further water was applied to achieve terminal drought conditions. Soil moisture measurements (m^3^/m^3^) were taken every morning during the 14-day terminal drought period imposed.

### Root characteristics Measurement using WinRHIZO™

WinRHIZO is an image analysis software specifically designed for automatic root measurements using a digitized scanner. Common bean shoot portions (above roots) were cut at the soil level. Harvested roots (after physiological maturity of pods), then removed from the PVC columns (pots) and washed thoroughly in a pan of water to remove soil particles. Labelled, washed roots were kept in plastic bags and stored in a refrigerator until measurements of root characteristics had been completed. Washed roots were spread out on the scanner glass (avoiding overlap of secondary roots) for image acquisition. As the root growth mass was extensive, as a precautionary measure, it was cut into pieces for measurements, after which the sum values were recorded. Root length, root surface area, root diameter, and root volume were recorded. After scanning, the individual’s root parts were gathered for oven drying, and the weight was recorded.

### Shoot and Root dry biomass

Plant shoots at harvest were cut at the soil surface and put in separate labelled paper bags and oven dried at 60 ℃ for 72 hours, and dry weights were determined. Root samples gathered in the refrigerator were transferred into labelled paper bags before drying in an oven at 60 ℃ for 72 hours, and their dry weights were determined using an analytical scale [Ohaus (Discovery), Ohaus Corp., Pine Brook, NJ, USA. Made in Switzerland. SN-1128511672].

### Days to first flowering and Days to 50 % flowering

Days to first flowering were recorded at the first appearance of a flower on a bean plant. Days to fifty per cent flowering were determined as when 50 % of that particular genotype had at least one open flower.

### Days to physiological maturity

Days to physiological maturity were measured when individual pods had fully developed and the colour turned cream/yellowish from green.

### Plant shoot reproductive-impairment assessment counts

Due to the high ambient temperature conditions experienced at the screen house, not all bean genotypes were able to pod. This resulted in differences in reproductive growth and development observed among the bean populations. Therefore, counted plant genotypes that: (i) did not flower, (ii) had their flowers aborted, (iii) pods aborted or dropped at their initial development, and (iv) genotypes that podded to physiological maturity with seeds (even if a single pod with a seed was considered a ‘seed-podded’). The focus of this study was centered on the seed-podded bean genotypes.

### Multilocation Trial

Twenty (20) drought-tolerant common bean lines (Table 4), including four selected promising genotypes (SEF 15, SEF 47, SEF 60, and SEF 62) and two check cultivars (Ennepa and Samenhyia, which are non-drought varieties), were evaluated both on-stations and on-farm during the year 2020 and 2021 major planting seasons.

**Table 4.** Bean genotype codes for the multilocation data.

| **CODES** | **GENOTYPES** |
|---|---|
| G1 | AWASH 1 |
| G2 | BFS 35 |
| G3 | BFS 39 |
| G4 | BFS 55 |
| G5 | BFS 60 |
| G6 | ENNEPA (non-drought variety) |
| G7 | SEF 15 |
| G8 | SEF 17 |
| G9 | SEF 29 |
| G10 | SEF 44 |
| G11 | SEF 47 |
| G12 | SEF 49 |
| G13 | SEF 52 |
| G14 | SEF 53 |
| G15 | SEF 55 |
| G16 | SEF 60 |
| G17 | SEF 62 |
| G18 | SEF 64 |
| G19 | SEF 9 |
| G20 | SEMANHYIA (non-drought variety) |

Three locations (Fumesua, Akomadan, and Kwadaso) in 2020 and four locations (Fumesua, Akomadan, Wenchi, and Kwadaso) in 2021 were considered. Each location and year were classified as an environment; in all, making seven environments (Table 5). The highest and lowest elevation locations were Akomadan and Kwadaso, with elevations of 397 and 248 meters above sea level (m.a.s.l.), respectively.

**Table 5.**
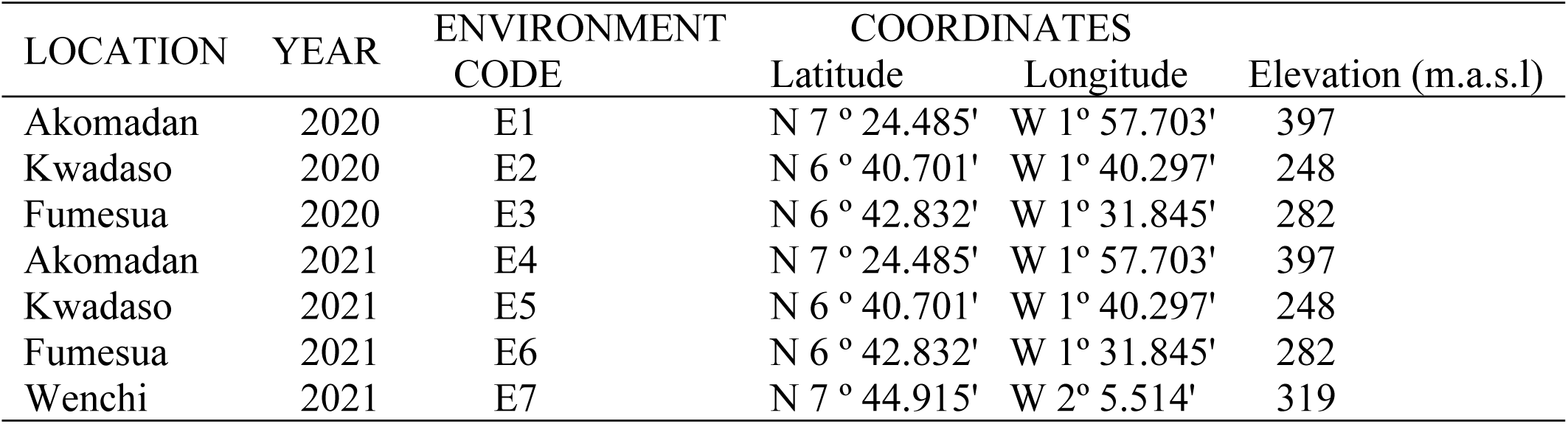
Description of field sites for the common bean multilocation trial conducted in Ghana during the 2020 – 2021 major seasons.

| LOCATION | YEAR | ENVIRONMENT CODE | COORDINATES |  |  |
|  |  |  | Latitude | Longitude | Elevation (m.a.s.l) |
|---|---|---|---|---|---|
| Akomadan | 2020 | E1 | N 7 º 24.485' | W 1º 57.703' | 397 |
| Kwadaso | 2020 | E2 | N 6 º 40.701' | W 1º 40.297' | 248 |
| Fumesua | 2020 | E3 | N 6 º 42.832' | W 1º 31.845' | 282 |
| Akomadan | 2021 | E4 | N 7 º 24.485' | W 1º 57.703' | 397 |
| Kwadaso | 2021 | E5 | N 6 º 40.701' | W 1º 40.297' | 248 |
| Fumesua | 2021 | E6 | N 6 º 42.832' | W 1º 31.845' | 282 |
| Wenchi | 2021 | E7 | N 7 º 44.915' | W 2º 5.514' | 319 |

The experimental design used was a randomized complete block design with three replications in all locations. Seeds were planted in four rows per plot; each row measured four meters (4 m) long at a planting density of 40 X 20, 40 cm between rows, and 20 cm within rows. Data collected included days to first flowering, days to 50% flowering, days to maturity, number of plants at harvest, five (5) plants pod weight, five (5) plant seed weight, 100 pod weight, seed weight per 100 pods, 100 seeds weight, plot pod weight, plot seed weight, and grain yield.

### Statistical Analysis

The statistical analyses were conducted using SAS (Statistics, version 9.4, SAS Institute, Cary, NC, U.S.A). A general linear regression model (GLM) was used for data analysis. Analyses of variance (ANOVA) were performed for each measured parameter using the generalized linear model (GLM). Again, using GLM, treatment mean comparison was assessed using the Duncan Multiple Range Test (DMRT). A PCA-biplot graph was used to visually discern and identify distinct subsets associated with variable traits and genotypes at same time. Pearson’s correlation analysis was conducted on variable traits at a level of significance of alpha = 0.05. Genotype mean yield and stability analysis was conducted across multilocation using a GGE biplot.

## Results and Interpretation

### Response of common bean genotypes to phosphorus and water treatment level combination

Due to the ambient high temperature recorded at the screen house, it imposed additional stress as heat, which affected grain yield development of bean genotypes; such that not all genotypes were able to reach physiological maturity. The plants that podded were mainly the SEF-bean genotypes (Table 6), which were from a related parental pedigree (based on the genetic background information).

**Table 6.**
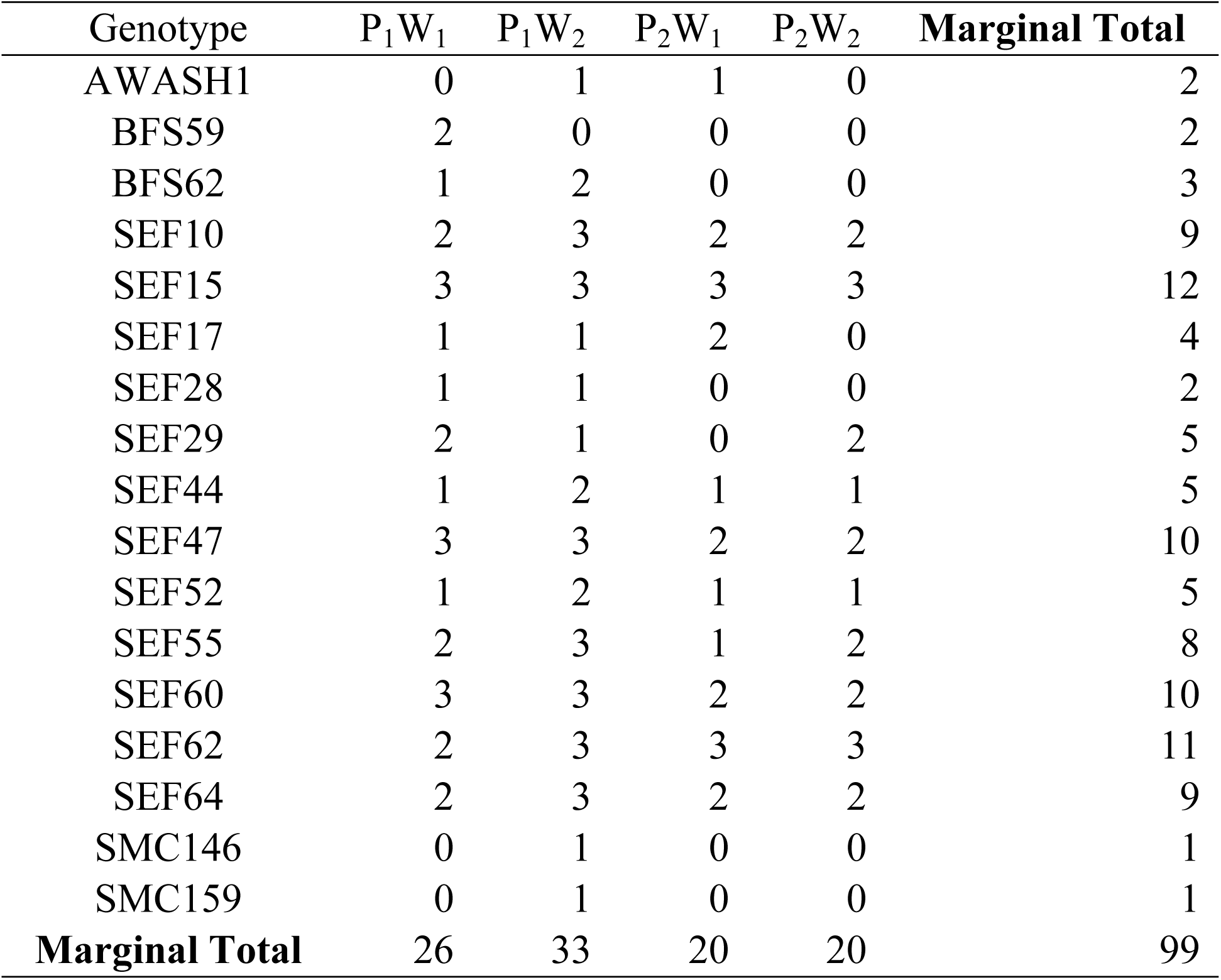
Number of seed-podded genotypes under phosphorus-water treatment levels.

| Genotype | P<sub>1</sub>W<sub>1</sub> | P<sub>1</sub>W<sub>2</sub> | P<sub>2</sub>W<sub>1</sub> | P<sub>2</sub>W<sub>2</sub> | **Marginal Total** |
|---|---|---|---|---|---|
| AWASH1 | 0 | 1 | 1 | 0 | 2 |
| BFS59 | 2 | 0 | 0 | 0 | 2 |
| BFS62 | 1 | 2 | 0 | 0 | 3 |
| SEF10 | 2 | 3 | 2 | 2 | 9 |
| SEF15 | 3 | 3 | 3 | 3 | 12 |
| SEF17 | 1 | 1 | 2 | 0 | 4 |
| SEF28 | 1 | 1 | 0 | 0 | 2 |
| SEF29 | 2 | 1 | 0 | 2 | 5 |
| SEF44 | 1 | 2 | 1 | 1 | 5 |
| SEF47 | 3 | 3 | 2 | 2 | 10 |
| SEF52 | 1 | 2 | 1 | 1 | 5 |
| SEF55 | 2 | 3 | 1 | 2 | 8 |
| SEF60 | 3 | 3 | 2 | 2 | 10 |
| SEF62 | 2 | 3 | 3 | 3 | 11 |
| SEF64 | 2 | 3 | 2 | 2 | 9 |
| SMC146 | 0 | 1 | 0 | 0 | 1 |
| SMC159 | 0 | 1 | 0 | 0 | 1 |
| **Marginal Total** | 26 | 33 | 20 | 20 | 99 |

Based on the factorial arrangement of the treatment levels, the maximum number of plants for a genotype to pod in all three replicates was 12. The criterion for a genotype to be selected as ‘promising’ was to have a double-digit total number of plants that have podded with seed (s). Therefore, genotypes SEF15, SEF 47, SEFE 60 and SEF 62 were selected as promising and had podded in all four levels of treatment with 12, 10, 10, and 11 plants, respectively.

The total number of plants under drought stress and low-P conditions consistently produced pods with grains. The P_1_W_2_ treatment level had the highest number of seed-podded plants of 33, followed by the drought stress and low-P condition (P_1_W_1_) with 26 plants. A similar trend runs through for these treatment levels in the number of pods, number of seeds and total seed weight as shown in Tables 7 to 8.

**Table 7.**
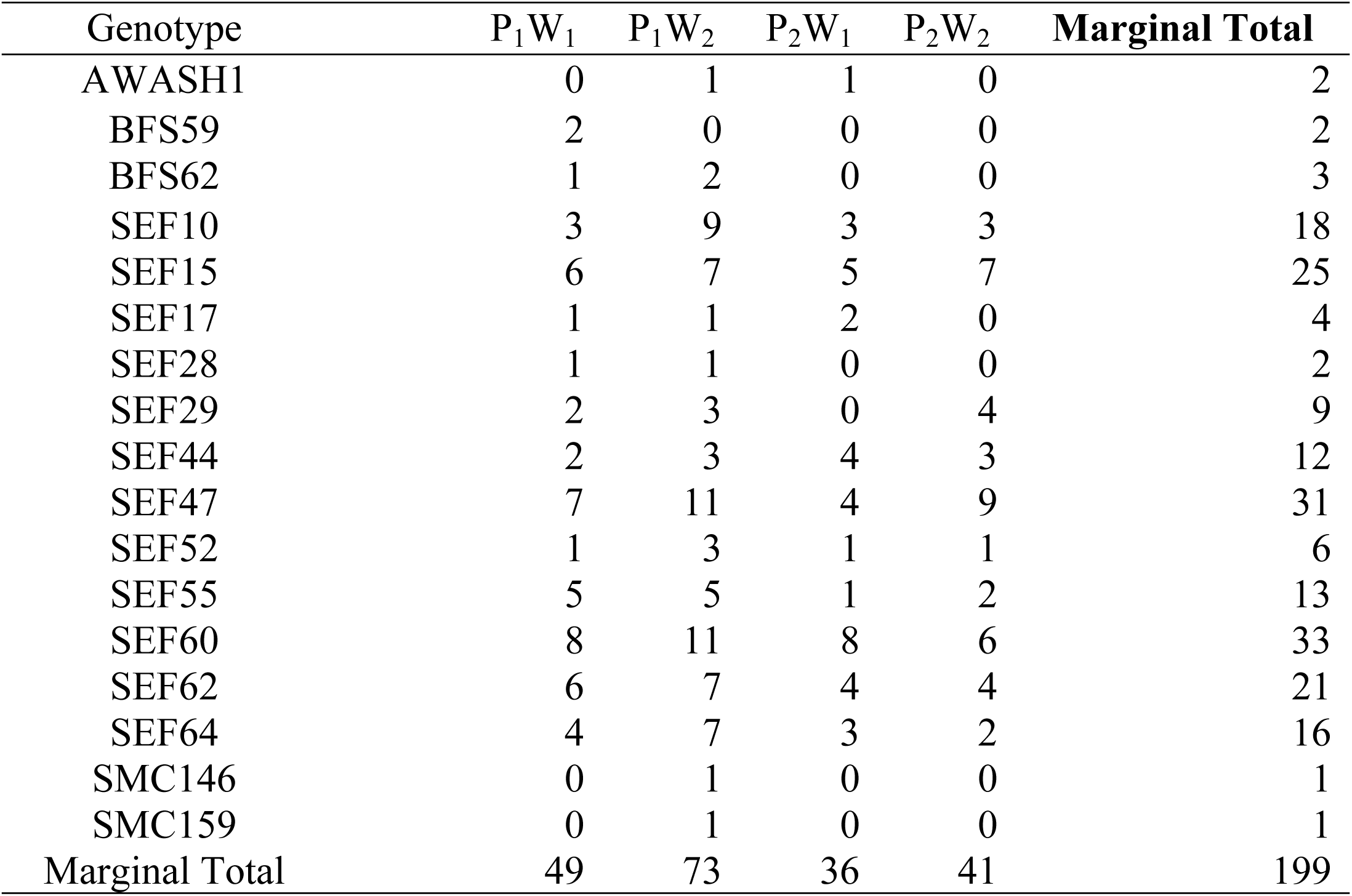
Number of pods produced by genotypes under phosphorus-water treatment levels.

**Table 8.** Total seed weight (g) of genotypes under phosphorus-water treatment levels.

| Genotype | P<sub>1</sub>W<sub>1</sub> | P<sub>1</sub>W<sub>2</sub> | P<sub>2</sub>W<sub>1</sub> | P<sub>2</sub>W<sub>2</sub> | **Marginal Total** |
|---|---|---|---|---|---|
| AWASH1 | 0 | 0.49 | 0.08 | 0 | 0.57 |
| BFS59 | 0.43 | 0 | 0 | 0 | 0.43 |
| BFS62 | 0.18 | 0.61 | 0 | 0 | 0.79 |
| SEF10 | 1.05 | 4.28 | 0.68 | 0.87 | 6.88 |
| SEF15 | 1.88 | 4.43 | 1.53 | 3.32 | 11.16 |
| SEF17 | 0.38 | 0.22 | 0.38 | 0 | 0.98 |
| SEF28 | 0.09 | 0.23 | 0 | 0 | 0.32 |
| SEF29 | 0.67 | 0 | 0 | 1.89 | 2.56 |
| SEF44 | 0.34 | 1.5 | 1.12 | 0.84 | 3.80 |
| SEF47 | 2.2 | 6.46 | 1.17 | 3.83 | 13.66 |
| SEF52 | 0.06 | 2.41 | 0.02 | 0.34 | 2.83 |
| SEF55 | 1 | 1.96 | 0.06 | 0.41 | 3.43 |
| SEF60 | 2.58 | 4.42 | 2.43 | 1.46 | 10.89 |
| SEF62 | 1.44 | 3.35 | 0.25 | 1.46 | 6.50 |
| SEF64 | 0.68 | 3.15 | 0.16 | 0.34 | 4.33 |
| SMC146 | 0 | 0.26 | 0 | 0 | 0.26 |
| SMC159 | 0 | 0.15 | 0 | 0 | 0.15 |
| **Marginal Total** | 12.98 | 33.92 | 7.88 | 14.76 | 69.54 |

Bean genotype SEF 60 had the highest total number of pods, 33, followed by SEF 47 with 31 pods (Table 7). Treatment P_1_W_2_ had a total of 73 pods, followed by P_1_W_1_ with 49 pods

The genotype SEF 47 produced the highest seed weight of 13.66 g, followed by SEF 15 with 11.16 g (Table 8). Treatment P_1_W_2_ produced the highest seed weight of 33.92 gm, followed by P_2_W_2_ treatment with 14.76 gm.

### Growth assessment at different combinations of phosphorus-water treatment interactions and drought-tolerant adaptation traits of common bean genotypes

Analysis of variance (ANOVA) of mean square values explained the variance of phosphorus and water treatment on genotype. The ANOVA (Table 9) showed a highly significant difference in growth response to phosphorus application. The genotype also showed a highly significant difference for all growth responses. The interaction effect of ‘phosphorus x water x genotype’ was not statistically different in response to growth parameters. There was a highly significant difference in plant growth response of dry root weight, dry shoot weight, and leaf chlorophyll content with phosphorus application. Again, the pod weight, number of seeds and total seed weight also indicated a significant difference in phosphorus application.

**Table 9.** ANOVA (Mean square values) of drought-tolerant common bean genotypes’ response to phosphorus and water treatment in a RCBD under screen house conditions.

| Source of variation | DF | Dry root weight | Dry shoot weight | Leaf Chlorophyll Content index | Leaf Yellowed | Number of Pods | Pod Weight | Number of Seeds | Total Seed Weight |
|---|---|---|---|---|---|---|---|---|---|
| Phosphorus | 1 | 25.84*** | 236.63*** | 558.78*** | 449.70*** | 1.31 | 3.41* | 30.4164* | 1.79* |
| Water | 1 | 0.56 | 5.1 | 25.9 | 87.74* | 0.95 | 5.29** | 14.15 | 1.99* |
| Phosphorus*Water | 1 | 0.024 | 0.09 | 3.39 | 0.49 | 0.28 | 1.93 | 4.67 | 1.01* |
| Genotype | 39 | 2.46*** | 15.54*** | 41.63*** | 26.41* | 3.32*** | 1.55** | 23.7221** | 0.79** |
| Phosphorus*Genotype | 39 | 0.26 | 2.12 | 13.33 | 15.36 | 1.19 | 0.24 | 5.63 | 0.14 |
| Water*Genotype | 39 | 0.39 | 1.97 | 13.16 | 26.54* | 1.04 | 0.57 | 9.53 | 0.34 |
| Phosphorus*Water*Genotype | 39 | 0.22 | 0.91 | 14.99 | 9.96 | 0.68 | 0.26 | 2.36 | 0.09 |
| Error |  | 0.44 | 1.58 | 17.68 | 16.77 | 0.7 | 0.54 | 7.63 | 0.3 |

*Alpha levels:* 0.05 = \*; 0.01= \*\*; 0 .001= \*\*\*

The genotype responses to dry root weight, dry shoot weight, leaf chlorophyll content, as well as the yield components (number of pods, pod weight, number of seeds and total seed weight) also showed highly significant differences. Therefore, any growth expression of the bean genotypes might not due to the interaction effect phosphorus and water treatments; rather, by their own genetic identity.

In this factorial experiment, where the ANOVA did not show a significant difference in treatment interaction effect of: phosphorus X water, water X genotype, and water X genotype X phosphorus, interpretation of treatment effects was then based on treatment means of dependent or response parameters (growth response parameters “Y”). The Duncan Multiple Range Test (DMRT) minimizes false results by adjusting the mean test for multiple range comparisons, and is useful for unplanned pair comparisons, particularly for comparisons of larger subsets of means. DMRT was therefore used as a post hoc test for the treatment pair comparison of different levels of phosphorus and water combinations on bean genotypes. The response of treatment mean values was assessed based on DMRT and ranked along their respective standard errors for all growth parameters on agronomic performance, phenological response, and yield components (Tables 10-12).

**Table 10.**
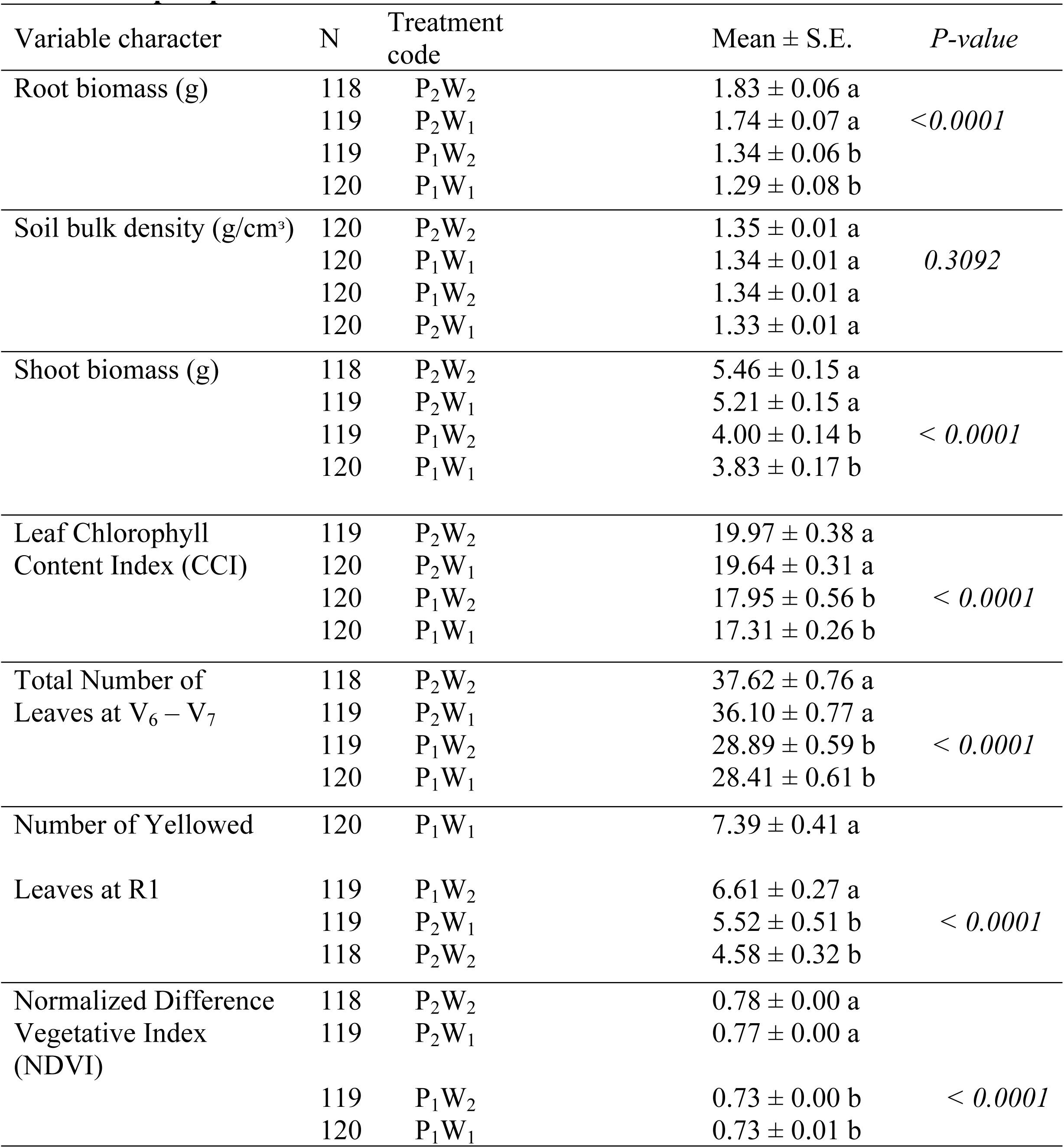
Agronomic mean performance of drought-tolerant common bean lines with phosphorus-water interactions under screenhouse conditions.

| Variable character | N | Treatment code | Mean ± S.E. | *P-value* |
|---|---|---|---|---|
| Root biomass (g) | 118 | P<sub>2</sub>W<sub>2</sub> | 1.83 ± 0.06 a |  |
|  | 119 | P<sub>2</sub>W<sub>1</sub> | 1.74 ± 0.07 a | *<0.0001* |
|  | 119 | P<sub>1</sub>W<sub>2</sub> | 1.34 ± 0.06 b |  |
|  | 120 | P<sub>1</sub>W<sub>1</sub> | 1.29 ± 0.08 b |  |
| Soil bulk density (g/cm<sup>3</sup>) | 120 | P<sub>2</sub>W<sub>2</sub> | 1.35 ± 0.01 a |  |
|  | 120 | P<sub>1</sub>W<sub>1</sub> | 1.34 ± 0.01 a | *0.3092* |
|  | 120 | P<sub>1</sub>W<sub>2</sub> | 1.34 ± 0.01 a |  |
|  | 120 | P<sub>2</sub>W<sub>1</sub> | 1.33 ± 0.01 a |  |
| Shoot biomass (g) | 118 | P<sub>2</sub>W<sub>2</sub> | 5.46 ± 0.15 a |  |
|  | 119 | P<sub>2</sub>W<sub>1</sub> | 5.21 ± 0.15 a |  |
|  | 119 | P<sub>1</sub>W<sub>2</sub> | 4.00 ± 0.14 b | *< 0.0001* |
|  | 120 | P<sub>1</sub>W<sub>1</sub> | 3.83 ± 0.17 b |  |
| Leaf Chlorophyll Content Index (CCI) | 119 | P<sub>2</sub>W<sub>2</sub> | 19.97 ± 0.38 a |  |
|  | 120 | P<sub>2</sub>W<sub>1</sub> | 19.64 ± 0.31 a |  |
|  | 120 | P<sub>1</sub>W<sub>2</sub> | 17.95 ± 0.56 b | *< 0.0001* |
|  | 120 | P<sub>1</sub>W<sub>1</sub> | 17.31 ± 0.26 b |  |
| Total Number of Leaves at V<sub>6</sub> – V<sub>7</sub> | 118 | P<sub>2</sub>W<sub>2</sub> | 37.62 ± 0.76 a |  |
|  | 119 | P<sub>2</sub>W<sub>1</sub> | 36.10 ± 0.77 a |  |
|  | 119 | P<sub>1</sub>W<sub>2</sub> | 28.89 ± 0.59 b | *< 0.0001* |
|  | 120 | P<sub>1</sub>W<sub>1</sub> | 28.41 ± 0.61 b |  |
| Number of Yellowed Leaves at R1 | 120 | P<sub>1</sub>W<sub>1</sub> | 7.39 ± 0.41 a |  |
|  | 119 | P<sub>1</sub>W<sub>2</sub> | 6.61 ± 0.27 a |  |
|  | 119 | P<sub>2</sub>W<sub>1</sub> | 5.52 ± 0.51 b | *< 0.0001* |
|  | 118 | P<sub>2</sub>W<sub>2</sub> | 4.58 ± 0.32 b |  |
| Normalized Difference Vegetative Index (NDVI) | 118 | P<sub>2</sub>W<sub>2</sub> | 0.78 ± 0.00 a |  |
|  | 119 | P<sub>2</sub>W<sub>1</sub> | 0.77 ± 0.00 a |  |
|  | 119 | P<sub>1</sub>W<sub>2</sub> | 0.73 ± 0.00 b | *< 0.0001* |
|  | 120 | P<sub>1</sub>W<sub>1</sub> | 0.73 ± 0.01 b |  |

The mean values for dry root biomass in genotypes with phosphorus interaction were significantly different from those in genotypes without phosphorus application. Mean dry root weight values of 1.83 and 1.74 g with phosphorus were higher than 1.34 and 1.29 g without phosphorus. Similarly, the mean dry shoot weight of genotypes with phosphorus treatment was significantly higher than that of genotypes without phosphorus. Values of 5.46 and 5.21 g for mean shoot biomass with phosphorus treatments exceeded the mean values of 4.00 and 3.83 g without phosphorus. A similar pattern of higher mean values was observed for the leaf chlorophyll content index (CCI), normalized difference vegetation index (NDVI), and the number of leaves (V6 – V7) with the optimal phosphorus treatment. However, the mean number of yellowed leaves counted at flowering (R1) was lower in genotypes with phosphorus treatment, measuring 5.52 and 4.58, compared to 7.39 and 6.61, in treatment without phosphorus.

In all phenological treatment responses (Table 11), the mean values for phosphorus application (P_2_W_2_ and P_2_W_1_) were lower than those without phosphorus application (P_1_W_1_ and P_1_W_2_). The mean values for days to flowering in genotypes without phosphorus treatments were 36 days, which was higher than genotypes with phosphorus application, ranging from 32 to 34 days. A similar trend was observed for days to 50% flowering, where the genotypes without phosphorus application had an increase in days to flowering ranging from 39 to 40 days, and genotypes with phosphorus application had 35 days. There was a general delay in flowering for genotypes with no phosphorus application.

**Table 11.**
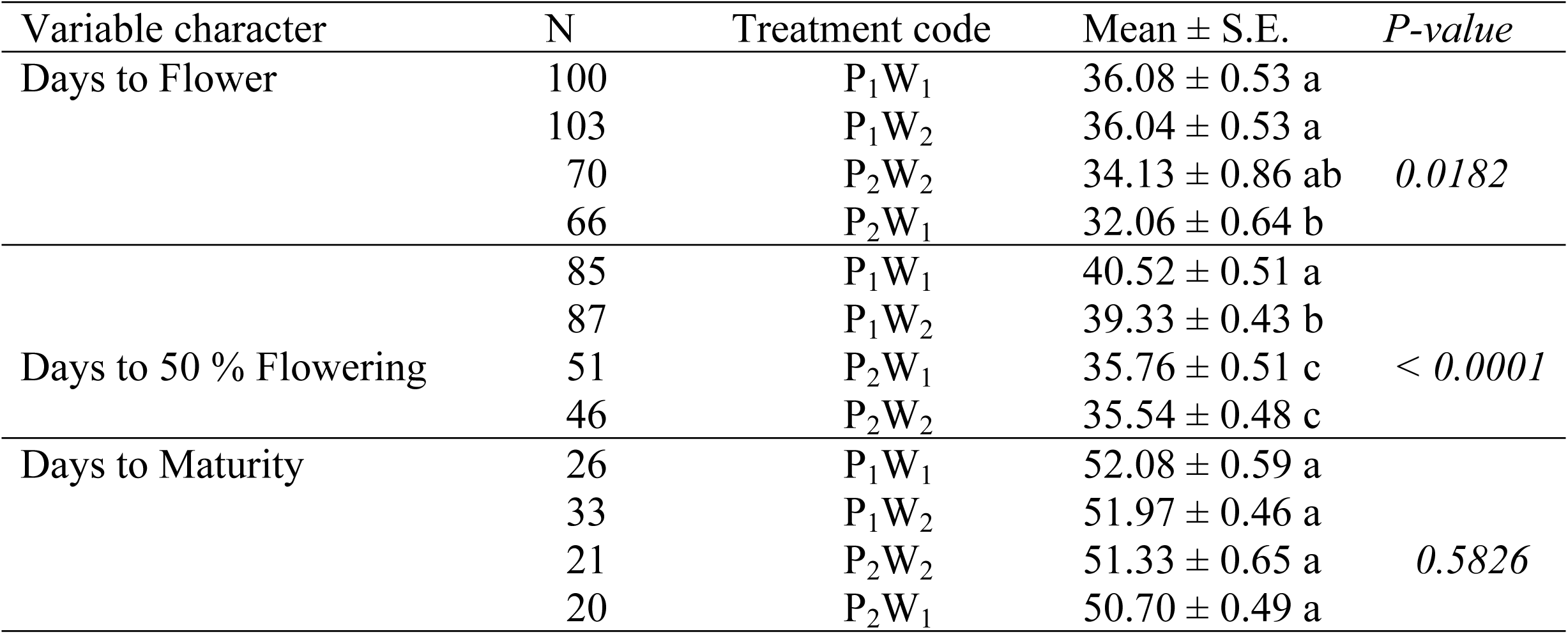
Phenological response of drought-tolerant common bean with phosphorus-water treatment interactions under screen-house conditions.

**Table 12.**
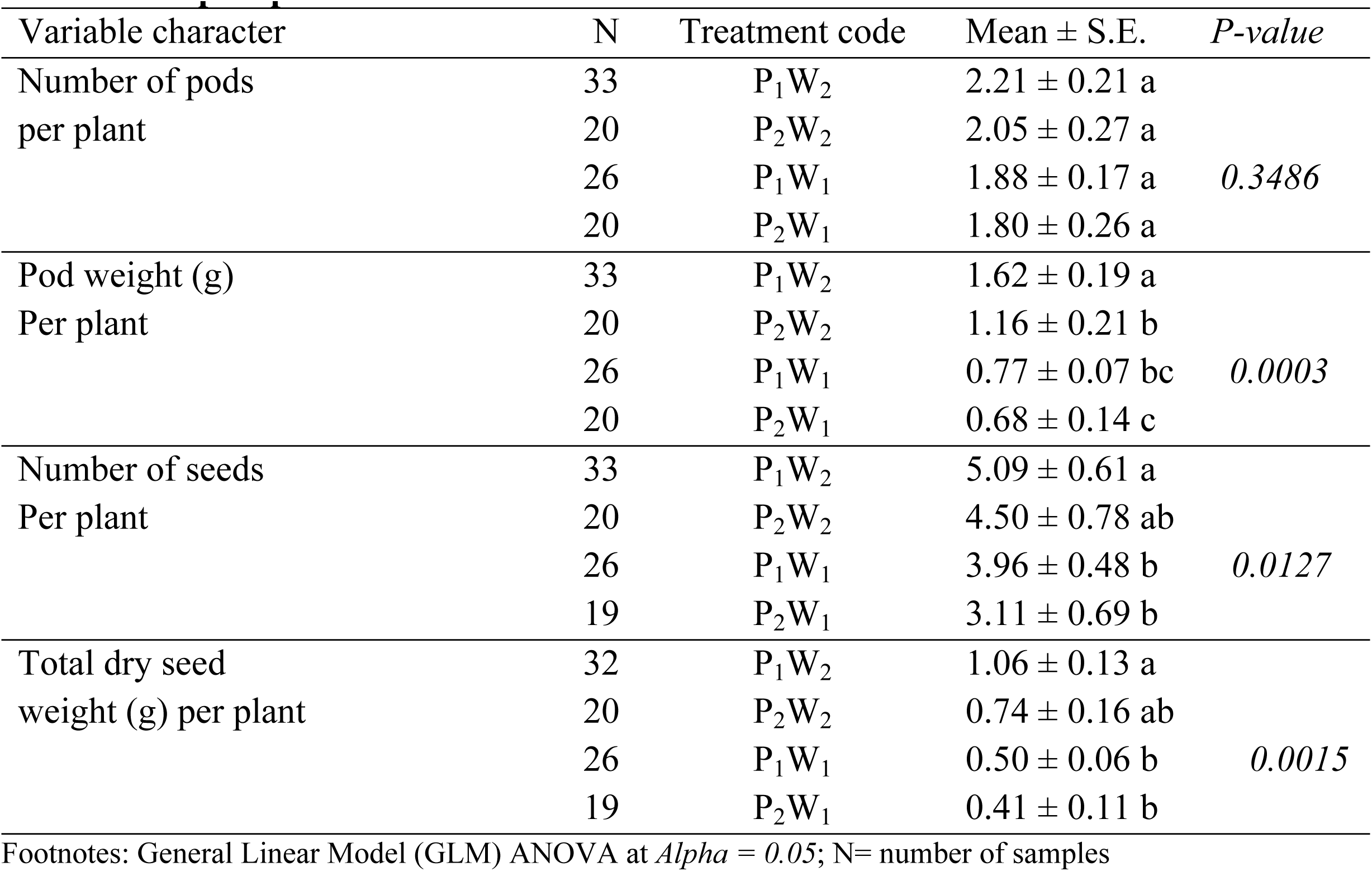
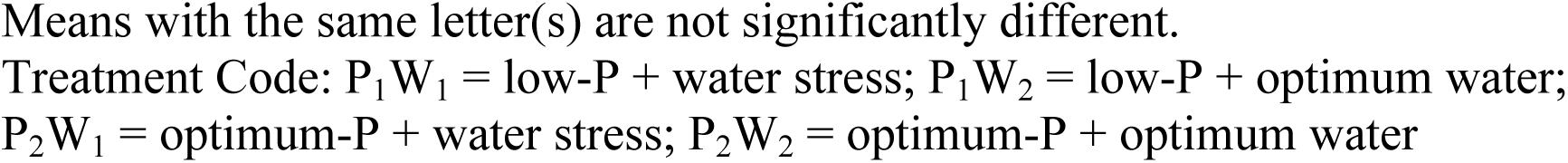
Performance of yield components of drought-tolerant bean genotypes with phosphorus-water treatment under screenhouse conditions.

| Variable character | N | Treatment code | Mean ± S.E. | *P-value* |
|---|---|---|---|---|
| Number of pods<br>per plant | 33 | P<sub>1</sub>W<sub>2</sub> | 2.21 ± 0.21 a |  |
|  | 20 | P<sub>2</sub>W<sub>2</sub> | 2.05 ± 0.27 a |  |
|  | 26 | P<sub>1</sub>W<sub>1</sub> | 1.88 ± 0.17 a | *0.3486* |
|  | 20 | P<sub>2</sub>W<sub>1</sub> | 1.80 ± 0.26 a |  |
| Pod weight (g)<br>Per plant | 33 | P<sub>1</sub>W<sub>2</sub> | 1.62 ± 0.19 a |  |
|  | 20 | P<sub>2</sub>W<sub>2</sub> | 1.16 ± 0.21 b |  |
|  | 26 | P<sub>1</sub>W<sub>1</sub> | 0.77 ± 0.07 bc | *0.0003* |
|  | 20 | P<sub>2</sub>W<sub>1</sub> | 0.68 ± 0.14 c |  |
| Number of seeds<br>Per plant | 33 | P<sub>1</sub>W<sub>2</sub> | 5.09 ± 0.61 a |  |
|  | 20 | P<sub>2</sub>W<sub>2</sub> | 4.50 ± 0.78 ab |  |
|  | 26 | P<sub>1</sub>W<sub>1</sub> | 3.96 ± 0.48 b | *0.0127* |
|  | 19 | P<sub>2</sub>W<sub>1</sub> | 3.11 ± 0.69 b |  |
| Total dry seed<br>weight (g) per plant | 32 | P<sub>1</sub>W<sub>2</sub> | 1.06 ± 0.13 a |  |
|  | 20 | P<sub>2</sub>W<sub>2</sub> | 0.74 ± 0.16 ab |  |
|  | 26 | P<sub>1</sub>W<sub>1</sub> | 0.50 ± 0.06 b | *0.0015* |
|  | 19 | P<sub>2</sub>W<sub>1</sub> | 0.41 ± 0.11 b |  |

Footnotes: General Linear Model (GLM) ANOVA at *Alpha = 0.05*; N= number of samples
Means with the same letter(s) are not significantly different.
Treatment Code: P<sub>1</sub>W<sub>1</sub> = low-P + water stress; P<sub>1</sub>W<sub>2</sub> = low-P + optimum water; P<sub>2</sub>W<sub>1</sub> = optimum-P + water stress; P<sub>2</sub>W<sub>2</sub> = optimum-P + optimum water

There was no significant difference in the means of soil bulk density regarding the four treatment combinations, which ranged from 1.33 to 1.35. Similarly, days to maturity among bean genotypes that were able to pod were also not significantly different from each other, and the mean ranged from 51 to 52 days. This affirmed that the seed-podded genotypes were from a related population of parental pedigree based on genetic background information, and with a relatively short cycle as a drought-tolerant genotype.

The yield indicators of seed-podded genotypes (Table 12) were as follows. The mean number of pods per plant was not significantly different within their respective treatments, which ranged from 1.8 to 2.2. The mean pod weight of genotypes was significantly different across all four treatment combinations (P1W1, P1W2, P2W1, and P2W2). The treatment combinations under well-watered conditions (P1W2, P2W2), with pod weights ranging from 1.16 to 1.62 g, were higher compared to those under water stress (P1W1, P2W1), which ranged from 0.68 to 0.77 g. Similarly, the mean number of seeds per plant in the optimal water treatment, ranging from 4.5 to 5.1, was higher than the 3.1 to 3.9 observed under water stress conditions.

A similar trend was observed for the mean total dry weight of seeds, where weight under optimum water treatments ranged from 0.7-1.1 g was higher than 0.4 - 0.5 g under the water stressed condition. There was a general pattern of grain yield reduction in all the yield components assessed under water stress treatment conditions when compared with the optimum water treatments.

Pearson’s correlation results (Table 13) revealed that the number of leaves yellowed just at flowering was positively correlated with yield attributes such as number of pods, pod weight, number of seeds and total dry seed weight; with high correlation coefficients of 0.86, 0.80, 0.78 and 0.84 (p-value < 0.001). However, the number of leaves that yellowed was negatively correlated with root characteristics and other agronomic traits.

**Table 13.** Pearson Correlation matrix of 18 agronomic traits of common bean genotypes revealed under different levels phosphorus and water at terminal drought.

| Parameter | No. Leaf before Flower | No. Leaf Yellowed | Dry Root Wt. | Soil Bulk Density | Dry Shoot Wt. | Mean Leaf CCI | NDVI | Days to Flower | Days to Maturity | No. of Pods | Pod Wt. | No. of Seeds | Total Seed Wt. | Days to 50% Flower | Root Length | Root Surface Area | Root Avg. Diameter | Root Vol. |
|---|---|---|---|---|---|---|---|---|---|---|---|---|---|---|---|---|---|---|
| No. Leaf before Flower | 1 |  |  |  |  |  |  |  |  |  |  |  |  |  |  |  |  |  |
| No. Leaf Yellowed | 0.05812 | 1 |  |  |  |  |  |  |  |  |  |  |  |  |  |  |  |  |
| Dry Root Wt. | 0.48002*** | -0.45151** | 1 |  |  |  |  |  |  |  |  |  |  |  |  |  |  |  |
| Soil Bulk Density | 0.24488 | -0.19419 | 0.44822** | 1 |  |  |  |  |  |  |  |  |  |  |  |  |  |  |
| Dry Shoot Wt. | 0.40948** | -0.55961*** | 0.56786*** | 0.27631 | 1 |  |  |  |  |  |  |  |  |  |  |  |  |  |
| Mean Leaf CCI | -0.00741 | -0.31461* | 0.06503 | -0.0301 | 0.18718 | 1 |  |  |  |  |  |  |  |  |  |  |  |  |
| NDVI | -0.21847 | -0.03875 | -0.13548 | 0.02352 | 0.07829 | 0.39699* | 1 |  |  |  |  |  |  |  |  |  |  |  |
| Days Flower | 0.19124 | -0.26278 | 0.54061*** | 0.27708 | 0.33985* | 0.09048 | -0.16153 | 1 |  |  |  |  |  |  |  |  |  |  |
| Days to Maturity | 0.12412 | -0.42317 | 0.35075 | 0.28785 | 0.39552 | 0.33713 | 0.4133 | 0.29835 | 1 |  |  |  |  |  |  |  |  |  |
| No. of Pods | -0.31004 | 0.86482*** | -0.83108*** | -0.27101 | -0.77468** | -0.44433 | 0.35017 | -0.68195** | -0.33046 | 1 |  |  |  |  |  |  |  |  |
| Pod Wt.. | -0.39063 | 0.80003*** | -0.81118*** | -0.26755 | -0.80296*** | -0.49967 | 0.25565 | -0.66325** | -0.33028 | 0.97044*** | 1 |  |  |  |  |  |  |  |
| No. of Seeds | -0.47029 | 0.78646*** | -0.82507*** | -0.18168 | -0.82041*** | -0.39861 | 0.3518 | -0.69692** | -0.30012 | 0.95667*** | 0.97995*** | 1 |  |  |  |  |  |  |
| Total Seed Wt. | -0.31506 | 0.84555*** | -0.77201** | -0.28533 | -0.78208*** | -0.54155* | 0.19865 | -0.59367* | -0.38803 | 0.94122*** | 0.93796*** | 0.91418** | 1 |  |  |  |  |  |
| Days to 50% Flower | 0.50802** | -0.2355 | 0.65309*** | 0.33019 | 0.40207* | 0.19568 | -0.11499 | 0.90114 | 0.43075 | -0.62614* | -0.58654* | -0.63569* | -0.56218* | 1 |  |  |  |  |
| Root Length | 0.21428 | -0.73227*** | 0.83966*** | 0.48355* | 0.49622* | 0.5667* | -0.00741 | 0.41267 | 0.43297 | -0.67297** | -0.66325** | -0.59785* | -0.65694* | 0.28762 | 1 |  |  |  |
| Root Surface Area | 0.2645 | -0.72525*** | 0.86556*** | 0.48774* | 0.51983* | 0.51549* | -0.04905 | 0.45267 | 0.45578 | -0.69919** | -0.68578** | -0.62748* | -0.67988* | 0.30132 | 0.99394*** | 1 |  |  |
| Root Avg. Diameter | 0.26386 | -0.74154*** | 0.8575*** | 0.49424* | 0.55222* | 0.47993* | -0.11935 | 0.44429 | 0.45241 | -0.75982** | -0.72896** | -0.67516** | -0.7436** | 0.281 | 0.95538*** | 0.97425** | 1 |  |
| Root Vol. | 0.31232 | -0.71553*** | 0.88344*** | 0.48365* | 0.54194* | 0.45946* | -0.09181 | 0.48522* | 0.47198 | -0.72165** | -0.70453** | -0.65511* | -0.69785** | 0.31523 | 0.97682*** | 0.99439*** | 0.98198*** | 1 |

*Alpha levels:* 0.05 = \*; 0.01= \*\*; 0 .001= \*\*\*
Footnotes: Mean Leaf CCI = Mean leaf chlorophyll content index; NDVI = Normalized difference vegetative index; Root Vol.= Root Volume; Wt.= Weight; No.= Number

Dry root weight was also positively correlated with bulk density, with Pearson’s coefficient of 0.45 (p-value = 0.0037) and other root characteristics such as root length, root surface area, root diameter and root volume. However, there was a negative relationship between root characteristics and grain yield attributes.

Dry shoot weight was positively correlated with dry root weight, with a coefficient of 0.57 (p = 0.0001) and other root characteristics. Dry shoot weight was, however, negatively correlated with number of pods, pod weight, number of seeds, and total seed weight with −0.77, −0.80, - 0.82 and −0.78, respectively (p< 0.001). Root characteristics such as root length, surface area, diameter and volume were negatively correlated with yield components such as number of seeds, pod weight, number of seeds, and total seed weight at a high level of significance (P < 0.01).

### Contributions of trait parameters (eigenvectors) with their respective main principal component axes

The principal components were explored in assessing the relative influence (expressed by the vector loadings or eigenvectors) of the original variables on each component. In this study, four principal components (PCs) were identified that together accounted for 86% of the total variation as follows: PC1 (57%), PC2 (14%), PC3 (9%) and PC4 (6%) (Table 12). Eigenvectors equal to or greater than |0.25| (absolute value) were considered as the logical cut-off points where each selected trait made an important contribution to the PC axes (highlighted in bold figures in Table 14).

**Table 14.** Relative contributions (eigen vectors) of phenotypic traits to the four main principal components generated using 18 traits of drought-tolerant common beans.

|  |  | **Eigenvectors** |  |  |
| Variable Characters | PC 1 | PC 2 | PC 3 | PC 4 |
|---|---|---|---|---|
| Number of Green leaves (V6 – V7) | 0.1039 | **-0.3774** | -0.0648 | **0.5398** |
| Number of Yellowed leaves (R1) | **-0.2704** | -0.1084 | 0.1048 | 0.2250 |
| Dry Root Weight | **0.2912** | -0.0286 | -0.1230 | 0.0861 |
| Soil Bulk Density | 0.1055 | **0.3576** | 0.0197 | 0.4677 |
| Dry Shoot Weight | **0.2587** | -0.1989 | 0.0430 | -0.0499 |
| Mean Leaf CCI | 0.1589 | 0.1348 | **0.4183** | **-0.4880** |
| NDVI | -0.0617 | 0.2021 | **0.6626** | 0.1189 |
| Days to Flower | 0.2061 | **-0.3435** | 0.2214 | 0.0691 |
| Days to Maturity | 0.1358 | 0.0448 | **0.4586** | **0.2550** |
| Number of Pods | **-0.2940** | 0.0949 | 0.0733 | 0.1333 |
| Dry Pod Weight | **-0.2911** | 0.1017 | 0.0242 | 0.1081 |
| Number of Seeds | **-0.2847** | 0.1771 | 0.0789 | 0.0794 |
| Total Seed Weight | **-0.2865** | 0.0569 | -0.0207 | 0.1528 |
| Days to 50 % Flowering | 0.1914 | **-0.3960** | 0.2456 | 0.0855 |
| Root Length | **0.2608** | **0.3047** | -0.0497 | 0.0347 |
| Root Surface Area | **0.2684** | **0.2802** | -0.0689 | 0.0961 |
| Average Root Diameter | **0.2782** | 0.2348 | -0.0794 | 0.0837 |
| Root Volume | **0.2736** | 0.2475 | -0.0879 | 0.1528 |
| Proportion of variance accounted for by PC | **0.57** | 0.14 | 0.09 | 0.06 |
| Cumulative proportion of variance accounted for by PC | **0.57** | 0.71 | 0.80 | 0.86 |
| Cumulative % of variance accounted for by PC | **57 %** | 71 % | 80 % | 86 % |

From Table 14, dry root weight, dry shoot weight, root length, root surface area, average root diameter, and root volume had high positive loadings on PC1, whereas number of yellowed leaves (R1), number of pods, dry pod weight, number of seeds and total seed weight had high negative loadings on the axis. PC1 axis was a contrast between some root traits on the one hand and some yield traits on the other hand. The root characteristics tend to result in reduced yield components, as expressed by PC1. In other words, genotypes with bulky roots tend to produce less yield.

Soil bulk density, root length and root surface area had high positive loadings on PC2, whereas number of green leaves (V6 – V7), days to flower and days to 50 % flowering had high negative loadings on PC2. The PC2 axis was a contrast between some root traits and some flowering traits. The genotypes that have bulkier roots tend to flower early. Leaf CCI, NDVI and days to maturity all had high positive loadings on PC3 axis. PC3 is therefore a weighted average of these traits; hence, a strong positive association among them. Furthermore, PC4 axis is a contrast between the number of green leaves (V6 – V7) (with high positive loading) and the mean Leaf CCI (with high negative loading); though with a very low eigen value (about 6%).

The first three PC axes, accounting for a total of 80% of the multivariate variation in the data matrix of the plant variates and covariates of the drought-tolerant common beans, were the most important. However, PC1 and PC2 scores were used for the biplots to examine the pattern of the relationships between and within the traits measured and the bean genotypes in the trial (Figure 3.2.2). The first principal component eigenvalue 57 % while the second principal component eigenvalue of 14 %; thus, the first two principal components together account for about 71 % of the total variance in the observed variables with the genotypes.

**Figure 1.**
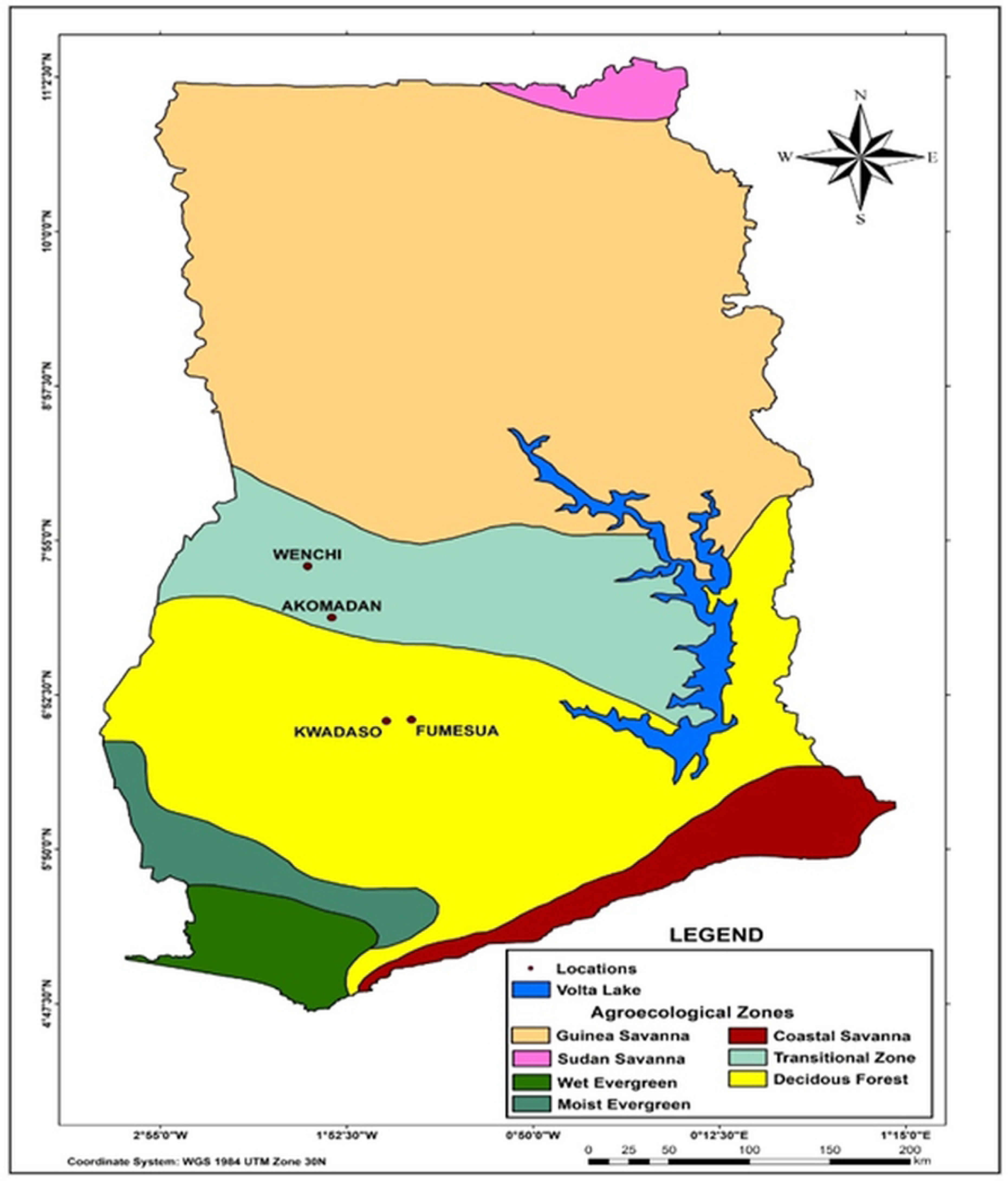
A Map of Ghana showing locations where common bean multilocation trials were evaluated

**Figure 2.**
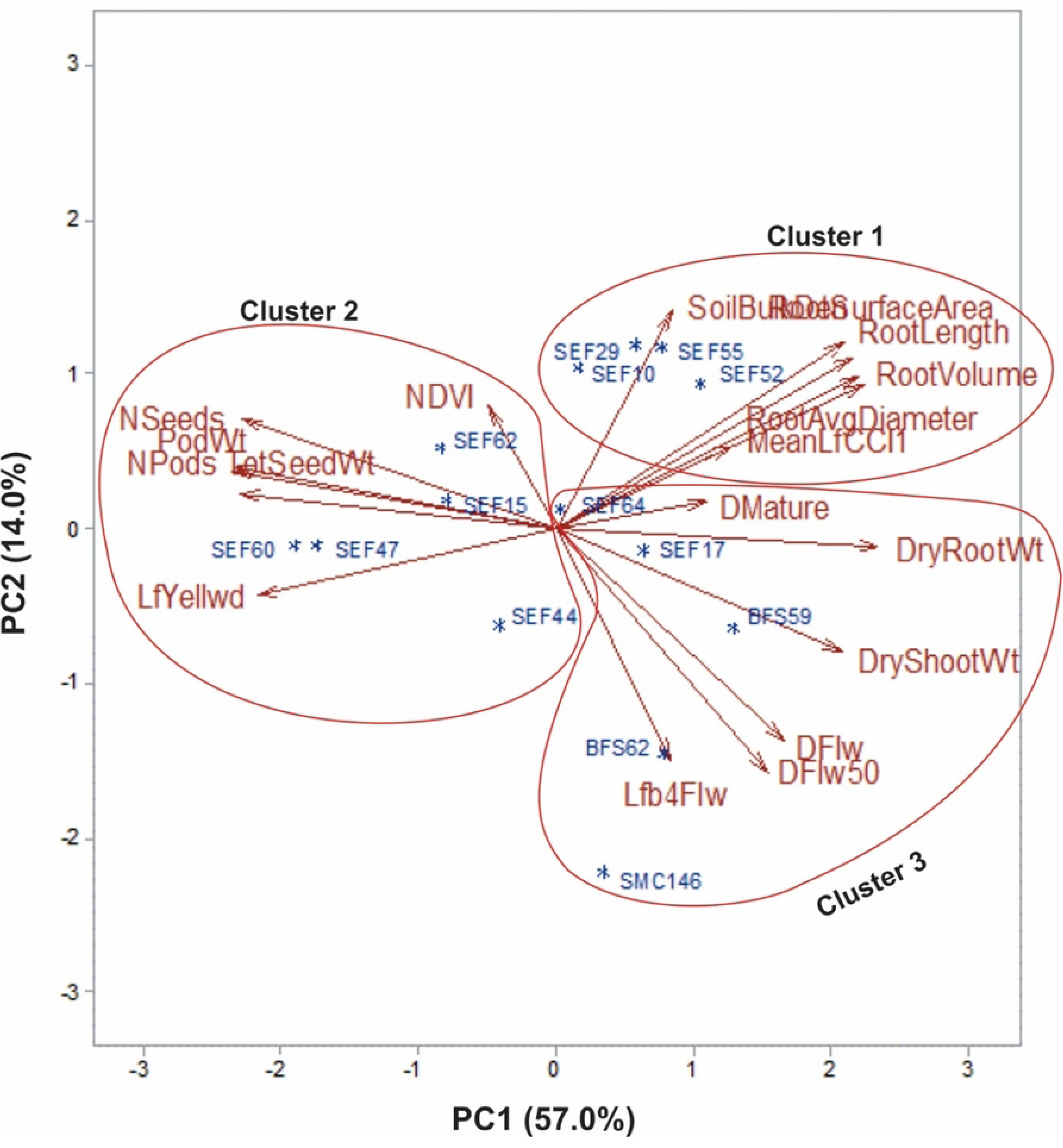
A PCA - Biplot of drought-tolerant common bean genotypes by trait association **Keynote:** NSeed= Number of seeds; PodWt= Pod weight; NPods= Number of pods; TotSeedWt= Total seed weight; LfYellwd= Leaf yellowed; NDVI= Normalized difference vegetation index; Soil bulkD= Soil bulk density; RootSurfaceArea= Root surface area; RootLenght= Root length; RootVolume= Root volume; RootAvgDiameter= Root diameter; MeanLfCCLI= Leaf chlorophyll index; DMature= Days to maturity; DryRootWt= Dry root weight; DryShootWt= Dry shoot weight; DFlw= Days to flowering; DFlw50= Days to 50% flowering; Lfb4Flw= Flower leaf bud.

**Figure 3.**
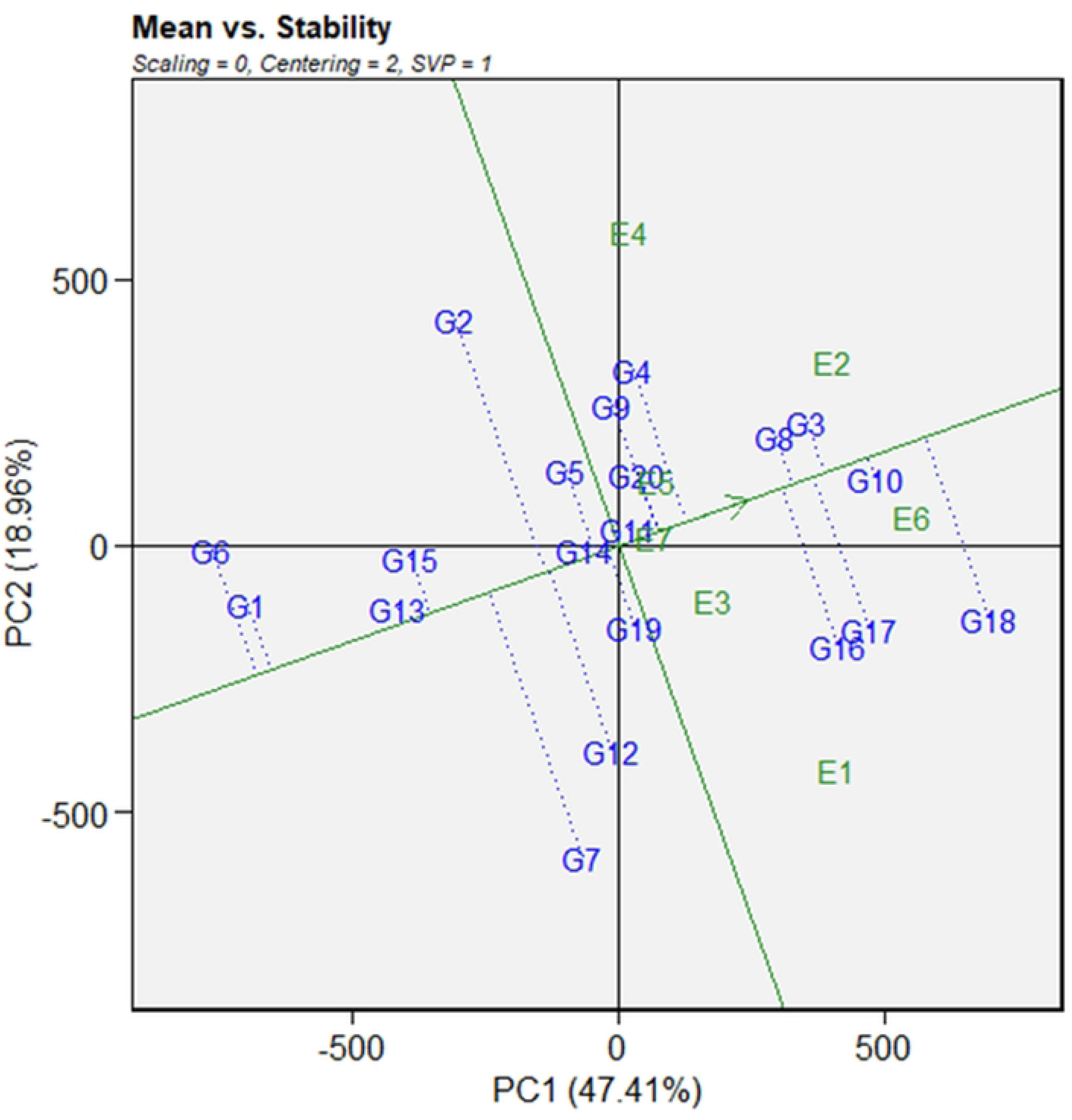
Mean vs Stability of GGE–biplot based on genotype x environment mean yield of 20 common bean accessions under seven environments during the 2020 and 2021 major planting seasons KEYNOTE: G1 = AWASH 1; G2 = BFS 35; G3 = BFS 39; G4= BFS 55; G5 = BFS 60; G6 = ENNEPA (check); G7 = SEF 15; G8 = SEF17; G9 = SEF 29; G10 = SEF 44; G11= SEF 47; G12 = SEF 49; G13 = SEF 52; G14 = SEF 53; G15 = SEF 55; G16 = SEF 60; G17 = SEF 62; G18 = SEF 64; G19 = SEF 9; G20 = SEMANHYIA (check).

The PCA-biplot of the treatment combinations and traits (Figure 2) revealed three major clusters associated with the podded genotypes. It also identified the genotypes relationship between and within the measured traits.

Multivariate trait (dependent variables) analysis using PCA and biplot with podded bean genotypes (subjects) revealed three clusters. The cluster analysis was derived from the genotype mean values of the measured traits (Table 15), which defined the seed-podded genotypes into three clusters. Cluster 1 comprised genotypes SEF 10, SEF 29, SEF 52 and SEF 55, which were more associated with root characteristics such as root surface area, root length, root volume, root diameter and soil bulk density. Cluster 2 also comprised of genotypes SEF 60, SEF 47, SEF 15, and SEF 62, which were associated with grain yield attributes, such as the number of seeds, total seed weight, number of pods, and pod weight. Cluster 3 comprised genotypes BFS 59, BFS 62, SEF 17, SEF 64, and SMC 146, which were characterized by some phenological events such as flower bud development, days to flowering, days to 50% flowering, days to maturity.

**Table 15.** Mean values of measured-traits as defined by the three clusters of bean genotypes in the PCA-biplot.

| **Cluster** | No. of Pods | Pod Wt. (g) | No. of Seeds | Total Seed Wt. (g) | Leaf Yellowed | Dry Root Wt. (g) | Root Length (cm) | Root Surface Area (cm<sup>2</sup>) | Root Avg. Diameter (mm) | Root volume (cm<sup>3</sup>) |
|---|---|---|---|---|---|---|---|---|---|---|
| 1 | 1.34 ±0.15 | 0.68 ±0.16 | 2.54 ±0.68 | 0.35 ±0.11 | 6.33 ±0.73 | **0.98 ±0.03** | **9775.72 ±129.45** | **792.01 ±14.85** | **1.49 ±0.04** | **5.17 ±0.15** |
| 2 | **2.58 ±0.26** | **1.46 ±0.17** | **5.71 ±0.54** | **0.97 ±0.11** | **11.59 ±0.98** | 0.56 ±0.07 | 5316.82 ±669.22 | 414.06 ±55.37 | 0.8 ±0.09 | 2.6 ±0.37 |
| 3 | 1.13 ±0.13 | 0.56 ±0.05 | 1.42 ±0.28 | 0.33 ±0.03 | 6.44±0.54 | 0.92 ±0.1 | 7265.36 ±718.7 | 586.82 ±51.53 | 1.16 ±0.08 | 3.84 ±0.31 |

The mean values of root characteristics for bean genotypes in cluster 1 stood out higher than genotypes in clusters 2 and 3. In the same way, mean values of yield components for genotypes in cluster 2 were higher than genotypes in clusters 1 and 3 (Table 15).

Genotypes in cluster-2 which were characterized by higher mean values of yield components were about doubled that of the mean values in clusters 1 and 3. For instance, the yield components such as: the number of pods, pod weight, number of seeds and seed weight in cluster 2 had mean values as: 2.58 ±0.26, 1.46 ±0.17, 5.71 ±0.54 and 0.97 ±0.11, respectively; when compared with their corresponding mean values in cluster 1 as: 1.34 ±0.15, 0.68 ±0.16, 2.54 ±0.68, 0.35 ±0.11 (Table 15).

Bean genotypes SEF 29, SEF 10, SEF 55, SEF 52, and SEF 17 were also associated with root characteristics, such as root length, root surface area, root volume, root diameter and dry root weight, and accordingly grouped as cluster-1. Genotypes forming cluster-1 were also characterized by higher mean values of root attributes, in which the root length, root surface area, root diameter and root volume had values of 9775.72 ±129.45, 792.01 ±14.85, 1.49 ±0.04 and 5.17 ±0.15.

The number of yellow leaves just at flowering and subsequently abscised was higher among genotypes in cluster-2 with 11.59 ±0.98 (almost doubled that in clusters 1 and 3). Bean genotypes, including SEF 17, SEF 64, BFS 59, BFS 62, and SMC 146, lacked a clear, distinct trait attribution but showed a mixed association of plant parameters such as days to flowering, days to 50% flowering, dry root weight and dry shoot weight, and were grouped as cluster-3 (Figure 3).

Linear discriminant analysis was performed with all 18 variables against the seed-podded genotypes, and a perfect discrimination with 0 % error and misclassification clustering was obtained (Figure 2). In furtherance of this, a stepwise discriminant analysis was conducted to eliminate redundant variables which otherwise would not contribute to discriminating genotypes. Among the 18 agronomic variables, the following three characters were retained: average root diameter, Normalized Difference Vegetative Index (NDVI measures the health of the plant) and number of seeds, which together accounted for 86.7 % of all variable information in the original data matrix. As a validation, a linear discriminant analysis was again performed with the three variables and a perfect discrimination of genotypes with 0 % error misclassification was obtained.

The average square canonical value (index for contribution) of the variable root diameter contributed to 41.0 %, followed by the vegetative index (NDVI) with 31.2 % and the number of seeds accounting for 14.5 %. The partial R-square values (index for strength) for average root diameter, NDVI and number of seeds were 0.8204, 0.6806 and 0.7222, respectively and were highly significant at the *p < 0.01* level of significance (Table 16).

**Table 16.** Stepwise discriminant analysis of three characters of drought and low-P tolerant common beans at the terminal drought condition.

| Characters | Partial R-squared | F-value | P-value | Average sq. Canonical correlation |
|---|---|---|---|---|
| Avg. root Diameter | 0.8204 | 25.12 | < 0.0001 | 0.410 |
| NDVI | 0.6806 | 10.65 | 0.0033 | 0.722 |
| Number of seeds | 0.7222 | 11.7 | 0.0031 | 0.867 |

### GGE biplot view on mean performance vs stability of bean genotypes

Genotypes evaluated for mean performance and stability within a mega-environment. An ideal genotype should demonstrate both high mean performance and stability within a mega-environment. The AEA of GGE biplot common bean mean performance is shown in Figure 3. The AEA abscissa points (arrow points to positive direction) to a higher mean yield across environments. Thus, genotypes G8, G3, G10, G16, G17 and G18 are above average yield performance. The mean vs stability view of GGE-biplot depicts G18 as the most yielding genotype across the environments, which is confirmed with 972 kg/ha, as the highest grain yield. Genotype G10 identified as the ideal genotype in terms of its high mean yield performance (907 kg/ha) and is highly stable across the environments (sits in AEA-abscissa with no projection along AEA-ordinate). The AEA ordinate separates genotypes with below-average mean yield from above-average mean performance. Genotypes G6 (check cultivar), G1, G15 and G13 were identified as below-average yield genotypes.

The stability of genotypes is measured by their projection onto the average tester coordinate (ATC-y-axis). The greater the absolute length of projection of a genotype, the less stable. Based on this requirement, bean genotype G11 was most stable but not the highest mean performance as near AEA abscissa with zero projection onto AEA ordinate; and thus, G2 and G7 were most unstable performing genotypes. Equally, other stable performing genotypes identified were G8 and G3 with short projections along the average tester coordinate (y-axis).

The mean vs stability view of GGE biplot discreetly grouped bean genotypes into above average performing genotypes (G3, G8, G10, G16, G17 and G18), below average genotypes (G6, G1, G15 and G13) based on AEA ordinate, which separates high performing (right direction) from least performing genotypes (left direction).

### Common bean grain yield performance across multi-environment assessment

Results of combined variance analysis (ANOVA) on grain yield of 20 bean genotypes in seven multi-environment (Table 17) showed that environment main effect (E), genotype main effect (G) and genotype by environment interactions (G X E) were highly significant (*P* < 0.001).

**Table 17.** Analysis of variance for the yield of 20 common bean genotypes in seven multi-environments.

| Sources of variation | d.f | SS | MS | F value | Pr (>F) |
|---|---|---|---|---|---|
| Replication | 2 | 387679 | 193839 | 4.1184 | 0.01727 * |
| Environment | 6 | 31535532 | 5255922 | 111.6709 | < 2.2e-16 *** |
| Genotype | 19 | 6068922 | 319417 | 6.7865 | 1.193e-14 *** |
| Environment X Genotype | 114 | 11778463 | 103320 | 2.1952 | 8.033e-08 *** |
| Residuals | 278 | 13084399 | 47066 |  |  |

Signif. codes: ‘\*\*\*’ =0.001; ‘\*\*’= 0.01; ‘\*’= 0.05

Mean performance of the 20 bean genotypes over seven environments listed in Table 18. The environment, genotypes, and G × E showed high levels of significance differences. Genotype G18 (SEF 64) had the highest mean yield of 972 kg/ha across all locations, followed by G10 (SEF 44) with a mean yield of 907 kg/ha. The least mean yield genotype was G6 (Ennepa, check) with 513 kg/ha. For some selected drought-tolerant bean accessions, genotypes such as G16 (SEF 60) and G17 (SEF62) had appreciable mean yield of 767 and 822 kg/ha, respectively; also included was G11 (SEF 47), being the most stable genotype with a yield of 782 kg/ha.

**Table 18.**
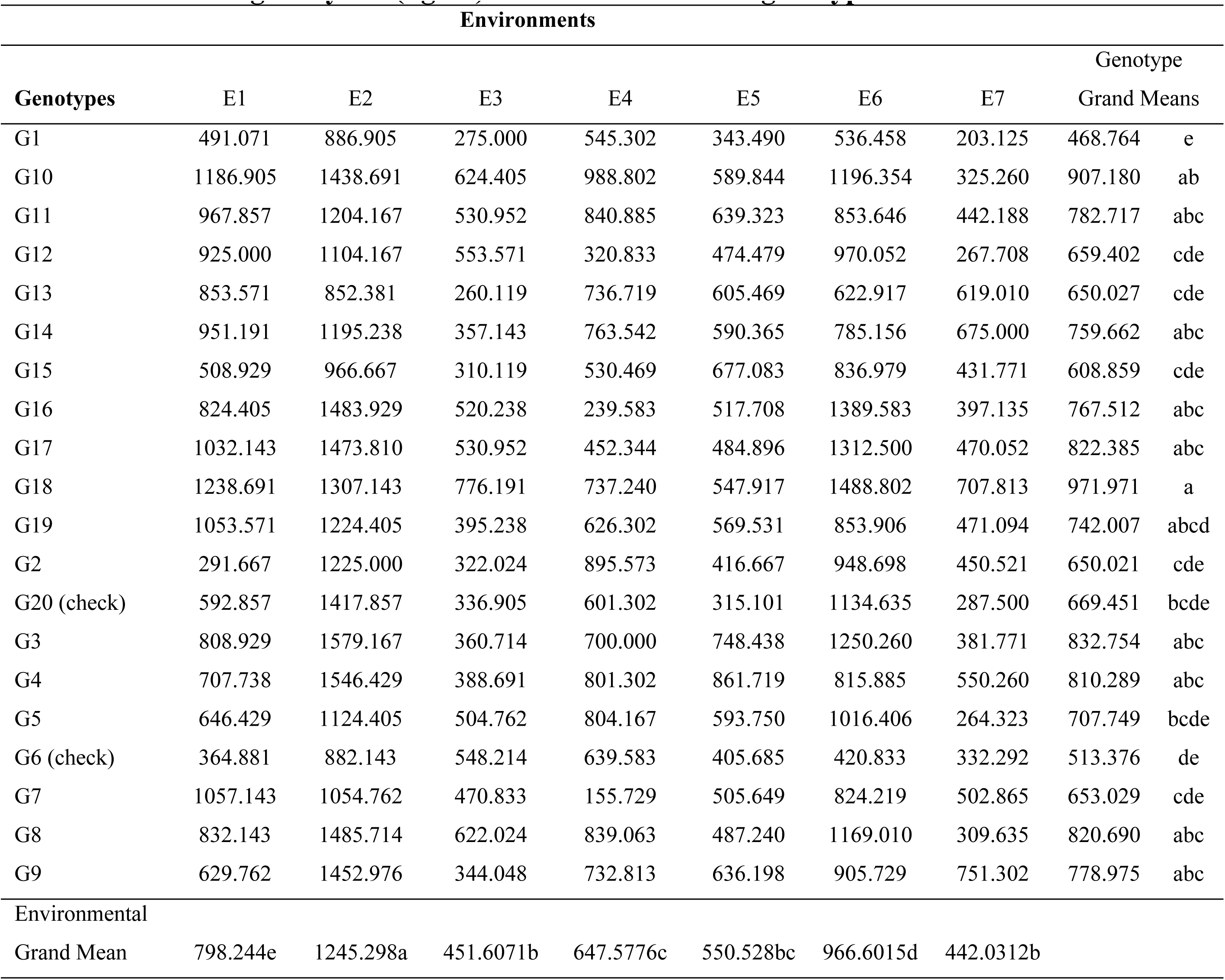
Means of grain yield (kg/ha) for 20 common bean genotypes in multi-environment.

| **Environments** |  |  |  |  |  |  |  |  |  |
| Genotypes | E1 | E2 | E3 | E4 | E5 | E6 | E7 | Genotype Grand Means |  |
|---|---|---|---|---|---|---|---|---|---|
| G1 | 491.071 | 886.905 | 275.000 | 545.302 | 343.490 | 536.458 | 203.125 | 468.764 | e |
| G10 | 1186.905 | 1438.691 | 624.405 | 988.802 | 589.844 | 1196.354 | 325.260 | 907.180 | ab |
| G11 | 967.857 | 1204.167 | 530.952 | 840.885 | 639.323 | 853.646 | 442.188 | 782.717 | abc |
| G12 | 925.000 | 1104.167 | 553.571 | 320.833 | 474.479 | 970.052 | 267.708 | 659.402 | cde |
| G13 | 853.571 | 852.381 | 260.119 | 736.719 | 605.469 | 622.917 | 619.010 | 650.027 | cde |
| G14 | 951.191 | 1195.238 | 357.143 | 763.542 | 590.365 | 785.156 | 675.000 | 759.662 | abc |
| G15 | 508.929 | 966.667 | 310.119 | 530.469 | 677.083 | 836.979 | 431.771 | 608.859 | cde |
| G16 | 824.405 | 1483.929 | 520.238 | 239.583 | 517.708 | 1389.583 | 397.135 | 767.512 | abc |
| G17 | 1032.143 | 1473.810 | 530.952 | 452.344 | 484.896 | 1312.500 | 470.052 | 822.385 | abc |
| G18 | 1238.691 | 1307.143 | 776.191 | 737.240 | 547.917 | 1488.802 | 707.813 | 971.971 | a |
| G19 | 1053.571 | 1224.405 | 395.238 | 626.302 | 569.531 | 853.906 | 471.094 | 742.007 | abcd |
| G2 | 291.667 | 1225.000 | 322.024 | 895.573 | 416.667 | 948.698 | 450.521 | 650.021 | cde |
| G20 (check) | 592.857 | 1417.857 | 336.905 | 601.302 | 315.101 | 1134.635 | 287.500 | 669.451 | bcde |
| G3 | 808.929 | 1579.167 | 360.714 | 700.000 | 748.438 | 1250.260 | 381.771 | 832.754 | abc |
| G4 | 707.738 | 1546.429 | 388.691 | 801.302 | 861.719 | 815.885 | 550.260 | 810.289 | abc |
| G5 | 646.429 | 1124.405 | 504.762 | 804.167 | 593.750 | 1016.406 | 264.323 | 707.749 | bcde |
| G6 (check) | 364.881 | 882.143 | 548.214 | 639.583 | 405.685 | 420.833 | 332.292 | 513.376 | de |
| G7 | 1057.143 | 1054.762 | 470.833 | 155.729 | 505.649 | 824.219 | 502.865 | 653.029 | cde |
| G8 | 832.143 | 1485.714 | 622.024 | 839.063 | 487.240 | 1169.010 | 309.635 | 820.690 | abc |
| G9 | 629.762 | 1452.976 | 344.048 | 732.813 | 636.198 | 905.729 | 751.302 | 778.975 | abc |
| Environmental Grand Mean | 798.244e | 1245.298a | 451.6071b | 647.5776c | 550.528bc | 966.6015d | 442.0312b |  |  |

The best high-yielding environment was E2, with a mean performance of 1245 kg/ha, followed by environment E6 with 966 kg/ha. The least performing environments were E7 and E3 with 442 and 452 kg/ha, respectively, and were not statistically different.

## Discussion

The results of ANOVA indicated that phosphorus application on bean genotypes was highly significant (*p < 0.001*) in all growth parameters in this study. Similarly, individual bean genotypes showed highly significant differences (*p < 0.001*) for growth traits. There was, however, no interaction effect (phosphorus X water X genotype), which suggests that the growth of drought-tolerant common bean genotypes was not affected by a synergistic growth response for phosphorus and water. The results of phosphorus-water factorial treatment interactions revealed that phosphorus application effect on common bean was more expressed on the agronomic and vegetative stages, while optimum water treatment was vital in the development of yield components such as pod development and seed filling. However, the interaction effect for the optimal phosphorus-water treatment on bean genotypes was not significantly expressed in terms of drought adaptation. According to Chaves (2003), plant traits for drought adaptation were influenced by genetic constitution rather than the treatment application effect or the stress induced. This ‘constitutive trait’, as proposed by Chaves (2003), was manifested in the bean genotypes with trait attributes of drought and heat tolerance were able to pod into seed under high temperatures; while genotypes with drought and heat sensitive could not pod into seed regardless of its optimum phosphorus-water conditions applied. The genotypic differences among drought bean populations were unraveled as differential responses in reproductive growth and development as a result of the ambient warm temperature experienced in the screenhouse.

There was no significant difference in soil bulk density in all PVC tube cylinders (pots); a critical baseline assessment to validate the fact that there was no effect of soil compaction, which could have negatively influenced root growth down through the soil profile. Days to maturity of podded bean genotypes were not significantly different among bean populations that podded with seeds, an indication that the seed-podded genotypes were from a closely related bean population of the same parental pedigree. An earlier field evaluation of these genotypes recorded 62 -71 days as days to maturity (Supplementary Table S2). There was, however, a reduction in days to physiological maturity (50 – 52 days) under screen-house conditions, which was linked to the drought escape mechanism for earliness (Chaves, Maroco and Pereira, 2003). For instance, it was observed that genotype ‘SEF 60’, after initial tagged with pod length (2.5 – 3.0 cm), within three days after imposing moisture stress (terminal drought), the full length of pods and seed filling were formed, which agreed with Smith *et al*. (2019) findings. Plant photosynthate remobilization trait was observed in bean genotypes such as SEF 15, SEF 44, SEF 47, SEF 60, and SEF 62 (cluster-2 in PCA biplot), which were associated with higher mean values of yield components (pod weight, number of seeds, total seed weight).

The root growth extension is one of the traits for drought stress tolerance in common bean plants, as proposed by Camilo (2021) agreed with the genotypes in cluster-1 in the PCA-biplot, with higher mean values of root characteristics. This root trait attribute was unraveled in some bean lines as depicted in the PCA-biplot for genotype by trait association. Bean genotypes such as SEF10, SEF29, SEF52 and SEF55 found in cluster-1 had higher mean values for their root characteristics. They had their drought tolerance anchored on root characteristics such as root length, surface area, root volume and root diameter for absorption of water and nutrients.

Genotypes in cluster-3 include SEF 17, SEF 64, BFS 59, BFS 62, and SMC 146, which consist of a mixture of bean lines with no apparent definitive trait attributions.

In the correlation analysis, the number of yellowed leaves was positively correlated with yield components such as the number of pods, pod weight and seed dry weight. Shoot attributes such as chlorophyll content, vegetative index, and number of leaves at flowering were negatively correlated with grain yield components. All these relationships parameters indicate resource remobilization from vegetative to reproductive structures, improving sink-strength. The yield components (number of pods, pod weight, total seed weight) were negatively correlated with the root characteristics (root length, root surface area, root diameter, root volume) for drought adaptations. According to Polania (2017), the negative correlation signals a trade-off strategy for plant survival and reproduction against drought stress. The survival strategies involve genotypes (cluster-1 genotypes) developing a strong and efficient root system for anchorage and absorption of water during a period of drought stress. The reproduction strategy involves plant resources being channeled for seed production (cluster-2 genotypes) during drought stress, often characterized by yield reduction compared with potential yield. The dynamics of growth variables, as captured in correlation analysis, therefore bring to the fore variable triggers for drought adaptation in common bean. The observed results reaffirm findings of many authors that photosynthate mobilization from shoot biomass to seed is considered a stress resistance mechanism for common bean when adjusted to terminal drought and low-P conditions (Beebe *et al*., 2008, 2013; Rao *et al*., 2017).

The variable parameter ‘number of yellowed leaves’ was assessed to evaluate the phosphorus treatment effect on common bean plants. The mean number of yellowed leaves was higher in bean plants with no phosphorus treatment for which eventually fell off. Potential drought-tolerant bean genotypes will exploit the mechanism for efficient resource remobilization to enhance sink-strength potential for grain production. output and a higher number of yellowed leaves as depicted in the PCA-biplot.

The 40 common bean genotypes used in this study all possessed drought traits and other trait attributes. The results have shown that bean genotypes with drought and heat tolerance were able to flower and develop pods with seeds under prevailing ambient high temperature in the screenhouse. The podded bean genotypes were fourteen, including SEF 15, SEF 44, SEF 47, SEF 60, SEF 62; SEF 10, SEF 29, SEF 52, SEF 55; SEF 17, SEF 64, BFS 59, BFS 62, and SMC 146. The study revealed two drought tolerance attributes for adaptability for common beans as rapid mobilization of photosynthetic assimilates into seed formation (improving yield components) and an extensive root growth system.

Other bean genotypes (SEF 15, SEF 44, SEF 47, SEF 60, and SEF 62) found in cluster-2 were characterized by yield trait attributes such as number of pods, pod weight, number of seeds, and total seed weight. In addition to these parameters, ‘leaf-yellowed’ and NDVI were also considered, an indication that channel resource allocation into sink-strength, which translated into grain yield output. Genotype attributes for drought tolerance could be linked to strong remobilization of photosynthates into seed production. From the discussion, it will be expedient to conclude that the negative correlation with a high level of significance for root growth characteristics against grain yield components further supports the PCA-biplot clustering for genotype by trait association, where there were clear and distinct genotypes by trait association for yield and root components. The PCA-biplot clustering approach supported with measured trait mean values was essential in the selection of bean genotypes with desired attributes for drought tolerance in bean breeding. Common bean growth is most sensitive to moisture stress at the reproductive phase, when terminal drought was imposed in this study, causing pod setting and filling failure and thus reduced yield output. Based on earlier drought studies, drought tolerance in the tropics is not a standalone constraint; other concomitant stress factors, such as heat and low soil fertility, come into play for consideration (Lynch *et al*., 2009; Amissah *et al*., 2015; Gautier, Denis and Locatelli, 2016; Lamaoui *et al*., 2018). Therefore, breeding and selection of bean genotypes with combined drought stress and low-P tolerance will promote variety development for food security in developing countries. Breeding common bean tolerant to drought stress and low-P fits into the premise for smart resilience in crop development to mitigate the effects of climate change, which is a threat to food and nutrition security.

The goal of the multilocational trial was to evaluate the yield performance of promising drought-tolerant common bean genotypes alongside the released varieties (check cultivars), for further testing and validation for release as cultivars. The combined analysis of variance (ANOVA) for environments (E), genotype (G), and G x E interactions was highly significant (p < 0.001), indicating response interactions of the genotypes with the environment. The presence of genotype-by-environment interactions confirms that certain genotypes perform better in specific environments and highlights the importance of assessing the comparative performance of candidate bean genotypes, check cultivars, and other bean accessions.

The GGE biplot explained about 66.4% of the total G+GE variation in the grain yield of drought-tolerant common beans. The GGE biplot showed G18 and G6 (check cultivar) as the highest (971 kg/ha) and lowest (513 kg/ha) yielding genotypes, respectively, across the seven environments. The two check cultivars, which were non-drought-tolerant, did not perform as well as the selected drought-tolerant bean genotypes evaluated. This drought trait adaptation might have influenced differential yield responses among bean genotypes.

In Ghana, the agroecological zones have been classified into six zones (Evergreen Forest, Deciduous Forest, Forest Savannah transition, Coastal Savannah, Guinea Savannah, and Sudan Savannah) based on climate, natural vegetation, and soil types. The two test environments, E2 and E6, were located in Kwadaso and Fumesua, respectively, in the deciduous forest zone, which recorded the two highest mean yields of bean production. This might be due to favourable growing conditions. For example, the deciduous forest is characterized by annual rainfall of 1,500 mm, compared to 1,300 mm in the transition zone. The choice of an agroecology location alone might not be the only factor influencing higher crop yields. Still, other local factors, such as bushfires and uncontrolled cattle grazing on open-field crops, especially in the Savannah regions, could also affect yield. (Bado and Bationo, 2018; Aniah, Kaunza-Nu-Dem and Ayembilla, 2019).

The mean yield versus stability view of the GGE biplot distinctly categorizes bean genotypes into above-average performers (G3, G8, G10, G11, G16, G17, and G18) and below-average performers (G6, G1, G15, and G13), based on the AEA ordinate, which separates high-performing genotypes (right side) from the least performing ones (left side).

The study identified four common bean genotypes (SEF15, SEF47, SEF60, and SEF62) that possess combined traits of drought-low-P and heat stress tolerance. These genotypes are likely to be well adapted to the semi-deciduous forest and Forest-Savannah transition agroecological zones in Ghana. It is important to highlight that one of the selected genotypes, SEF 47 (G11), on further on-farm multilocation evaluation, has received provisional approval from the National Varietal Registration and Release Committee (NVRRC) for registration and release in August 2025.

## Conclusion

The study identified four selected common bean genotypes, namely SEF 15, SEF 47, SEF 60, and SEF 62, with combined traits of drought and low-P tolerance, which will be suitably adapted to the semi-deciduous forest and Forest-Savannah transition agroecological zones in Ghana. The root growth characteristics and grain yield components are trait attributes for selecting drought-tolerant common beans.

## Recommendation

Further testing of selected bean genotypes at on-farm multilocation is required for the release of the selected drought and low-P-tolerant common beans and their subsequent dissemination to farmers. In this way, food and nutrition security in the country will be enhanced.

